# Structural Complexity in the Maize Pangenome Graph Is Generated by Transposable Elements and Sorted by Selection

**DOI:** 10.64898/2026.11.26.769393

**Authors:** Ata Ul Haleem, Karl Schmid

## Abstract

**Key message:** Transposable elements generate the structural complexity of the maize pangenome graph, sweeps simplify it, maintained polymorphism preserves it, and this structural context is reflected in gene expression.

Pangenome graphs capture the structural variation that linear references miss, but what generates their complex regions, whether these are targets of selection and whether a gene’s structural context affects its expression is unknown. These questions were addressed with a graph of 58 chromosome-level maize assemblies (57 inbred lines and a teosinte accession), a genome dominated by transposable elements (TEs). Between the segments shared by all assemblies, the conserved intervals, bubbles open where assemblies diverge; every bubble’s complexity was scored by the number and length of its paths and bubbles were classified as high-, medium- or low-complexity. TEs are 96% of the annotations in high-complexity bubbles, whereas genes concentrate in low-complexity bubbles and conserved intervals; genes confined to complex bubbles are enriched for transposase activity, chromatin constituents and defence responses. To test for selection, Tajima’s ***D*** was computed in 10-kb windows from 38.5 million SNPs of the independent Maize 282 association panel; neutral demographic models place fewer than 2% of simulated windows in its 5% tails. The lower tail, the sweep-like windows, holds as many bubbles as the rest but simpler ones, mostly large TE presence–absence variants; the upper tail, with an excess of intermediate-frequency alleles, holds the most complex ones. This holds across window sizes and recombination rates and within the temperate lines, and the graph’s structural variant allele frequencies agree. The structural context of a gene shows in its expression: genes confined to complex bubbles are expressed in fewer tissues than genes in conserved intervals, and 1,707 genes differ in expression between NAM founders with different structural variant alleles. Structural complexity in maize is thus TE-generated standing variation, reduced by hard sweeps and preserved by maintained polymorphism, not a target of selection, and reflected in gene expression.

## 1 Introduction

Structural variants (SVs) represent a key aspect of genomic diversity, encompassing insertions, deletions, duplications, inversions, and translocations that can involve large DNA segments (Gabur et al. 2019; Yang et al. 2019). Unlike single-nucleotide polymorphisms (SNPs), which capture minor changes at the single-nucleotide level, SVs have profound effects on genome structure and function. These variants have been recognized as drivers of phenotypic variation, facilitating adaptive evolution in response to environmental pressures (Alkan et al. 2011). Population-scale catalogues of SVs now exist for many plant species. They agree that most SVs are deleterious and are removed by purifying selection, in grapevine, rice and cacao (Zhou et al. 2019; Kou et al. 2020; Hämälä et al. 2021) as in Arabidopsis, where large rearrangements are rare and private to single accessions (Lian et al. 2024), and that the SVs which persist tend to include causal variants of domestication and improvement traits, in tomato (Alonge et al. 2020), soybean (Liu et al. 2020b), rice (Qin et al. 2021), rapeseed (Song et al. 2020; Zhang et al. 2024), wheat (Walkowiak et al. 2020), potato (Tang et al. 2022), cotton (Jin et al. 2023) and barley (Jayakodi et al. 2024); the evolutionary questions this raises, how SVs form, how they affect recombination and fitness, which forms of selection remove or maintain them, and what part they play in adaptation and speciation, are set out in the roadmap of Mérot et al. (2020). In maize, SVs underlie domestication and improvement traits and account for much of the genomic difference between inbred lines (Hufford et al. 2021; Yang et al. 2019; Jiao et al. 2017). As one of the most genetically diverse crops, maize (*Zea mays* L.) offers an exceptional model for studying the impact of SVs on genome evolution and adaptation.

Until recently, genomic studies in maize have relied heavily on linear reference genomes (e.g., the B73 genome). However, these references often fail to capture the full extent of genetic diversity, particularly in regions of structural variation (Golicz et al. 2016). In maize, a genome-wide association study of 942 inbred lines detected a known virus-resistance gene only with the reference assembly that contains it (Gage et al. 2019). The pangenome concept, in which a core genome shared by all individuals of a species is distinguished from a dispensable part present in only some of them, was introduced for plants from maize, where the dispensable part consists mostly of TEs (Morgante et al. 2007), and pangenomes built from several assemblies now exist for cereals, legumes, vegetables, fruit and tuber crops (Della Coletta et al. 2021; Schreiber et al. 2024). A pangenome graph stores such a collection as one data structure: sequence shared by the assemblies is kept once as a segment, links join consecutive segments, and where the assemblies differ the graph opens a bubble, a region between two shared segments through which several routes are possible (Garrison et al. 2018; Eizenga et al. 2020). Each assembly is one route through the graph, so the graph records the structural variant alleles of a locus (SV alleles, the forms that the assemblies carry there) and their relations rather than one reference and a list of variants relative to it. The minigraph software builds such graphs incrementally from chromosome-level assemblies, keeping the reference as a backbone and adding only sequence that diverges from it by 50 bp or more (Li et al. 2020); graphs of this kind underlie the draft human pangenome reference (Liao et al. 2023; Hickey et al. 2024), the tomato graph pangenome in which structural variants genotyped against the graph raised the heritability captured by association mapping (Zhou et al. 2022), and population-scale catalogues of structural variation in soybean, rice and barley (Liu et al. 2020b; Qin et al. 2021; Jayakodi et al. 2024).

In maize, structural variation is largely a product of transposable elements (TEs), which make up about 85% of the genome (Schnable et al. 2009). TEs have accumulated in successive waves of amplification (SanMiguel et al. 1998; Baucom et al. 2009) and differ in their presence between inbred lines across much of the genome (Hufford et al. 2021). The first comparisons of allelic regions between inbred lines found that two haplotypes share their genes but differ in nearly all intergenic retrotransposons (Fu and Dooner 2002; Brunner et al. 2005), Helitrons were shown to carry gene fragments between haplotypes (Morgante et al. 2005), and this TE-generated dispensable genome is the origin of the pangenome concept in plants (Morgante et al. 2007); genome-wide surveys have since scored copy-number and presence–absence variation at thousands of loci (Springer et al. 2009; Hirsch et al. 2014; Anderson et al. 2019; Qiu et al. 2021) and described the TE landscape of the reference as an ecosystem of families with distinct insertion preferences and ages (Stitzer et al. 2021). Chromosome-level assemblies of the 26 NAM founders (Hufford et al. 2021), of the founders of Chinese hybrid breeding programs (Wang et al. 2023), of European Flints (Haberer et al. 2020) and of Mo17 at telomere-to-telomere completeness (Chen et al. 2023), together with a pan-Zea map of 721 accessions (Gui et al. 2022), now make this variation accessible at assembly resolution. In a pangenome graph this variation appears as bubbles, regions where the routes of the assemblies through the graph, their walks, diverge and rejoin, and the number of possible paths and segments and their lengths describe how many structural haplotypes a locus carries. Whether such structurally complex regions are targets of recent positive selection, or on the contrary the regions in which recent sweeps are absent, is open, and the two interpretations predict opposite associations between structural complexity and the frequency spectrum of the surrounding SNPs. Under the first, TE insertions supply adaptive alleles, as the Hopscotch retrotransposon upstream of *tb1* that was selected during domestication (Studer et al. 2011) and the CACTA element in *ZmCCT* that reduced photoperiod sensitivity and accelerated the spread of maize after domestication (Yang et al. 2013) show, and loci at which many TE-derived structural haplotypes segregate would be enriched for sweep signatures. Under the second, which is the hypothesis of this study, the number of structural haplotypes at a locus follows its genealogy: a sweep carries one haplotype to high frequency and removes the linked variation (Maynard Smith and Haigh 1974), structural haplotypes included, whereas polymorphism that is maintained accumulates them, so complexity should be low in sweep-like regions and high where intermediate-frequency alleles are in excess. The clearest case of the second interpretation is in Arabidopsis, where the structurally most dynamic regions of the genome are clusters of immune receptor (NLR) genes, whose presence–absence polymorphisms are maintained over millions of years by balancing selection (Stahl et al. 1999; Van de Weyer et al. 2019; Göktay et al. 2021), which rearrange by accession-specific tandem duplication (Jiao and Schneeberger 2020) and whose alleles cause hybrid incompatibilities (Bomblies et al. 2007; Chae et al. 2014). Whether the structural complexity of a locus as a whole, the number of structural haplotypes a population holds there, is associated with recent positive selection has not been tested, because signatures of selection are usually inferred from the site-frequency spectrum of SNPs in large diversity panels (Tajima 1989; Hufford et al. 2012), whereas structural complexity can only be read from assemblies, and the two have rarely been brought into the same coordinate system. The same holds for expression: TE insertions and structural variants in and near genes alter their expression (Feschotte et al. 2002; Chuong et al. 2017), in Arabidopsis (Hollister and Gaut 2009; Wang et al. 2013) as in maize (Makarevitch et al. 2015) and tomato (Alonge et al. 2020), but how the structural context of a gene in the pangenome relates to its expression across tissues and genotypes is largely unexplored.

The problem this study addresses follows from these gaps. In a genome in which TEs generate most of the structural variation, the structural complexity of a locus can be interpreted in two ways: as the product of recent selection, which would make the complex regions the places to look for adaptive variation, or as standing variation in regions without recent sweeps, which would make them the places where the most variation has survived. The two interpretations imply opposite uses of a pangenome in breeding, and they can be told apart because they predict different genealogies: a selective sweep leaves few lineages at a locus and therefore few structural haplotypes, whereas maintained polymorphism leaves many. The question has become answerable because chromosome-level assemblies of maize are now numerous enough for a graph to measure, locus by locus, how many structural haplotypes a representative panel holds, and because a SNP panel of the same breeding germplasm, genotyped against the same reference, lets the genealogy at each locus be read independently of the graph and compared with neutral expectations, that is, the distribution of gene genealogies under a given demographic history. The methodological step is to bring the two into one coordinate system, the B73 backbone of the graph, so that the frequency spectrum of a window can be compared with the topology of the bubbles it contains, and to use coalescent simulations of the published demography of maize to state what neutral history and sweeps do to each. All chromosome-level maize assemblies public in August 2024 were used, one per cultivar, because they are the complete set on which such a graph can be built, cover the main breeding groups and include a teosinte accession, and the Maize 282 association panel was used because its HapMap 3.2.1 genotypes are the deepest public SNP data set on the B73 reference, called from short reads independently of the graph, and because 243 of its 277 lines are not among the assemblies, so that the frequency spectrum is measured largely on genomes other than those that define the bubbles.

A graph was built from a non-redundant panel of 58 chromosome-level genome assemblies in order to: (1) map SVs across the maize genome as bubbles of a pangenome graph, (2) quantify the structural complexity of each bubble from the number of its segments and paths, the length of its paths and the presence of an inversion and classify the bubbles by this score into low-, medium- and high-complexity classes, the reference sequence outside bubbles forming a fourth, highly conserved class, (3) describe the TE and gene content of these classes and the population structure recorded in the SV genotypes, and (4) test, with a frequency-spectrum scan of an independent SNP panel, whether structurally complex regions bear signatures of recent selection, and (5) relate the structural context of genes to their expression in the B73 developmental atlas and the NAM founder lines. The expected outputs are an annotation of the reference genome into complexity classes, a test of whether complex regions are targets of selection, and a reproducible pipeline that can be rerun as assemblies accumulate. For breeding, the annotation identifies the loci at which SNP markers and short-read genotypes are reliable and those at which the SV allele must be genotyped directly, from a haplotype graph (Bradbury et al. 2022) or from the pangenome graph; such a step has raised the heritability captured by association mapping in tomato (Zhou et al. 2022). The selection test determines whether the complex regions are the product of recent selection, and hence the first place to search for adaptive variation, or standing variation that recent sweeps have spared (Section 5).

## 2 Results

### 2.1 A non-redundant panel of 58 maize genomes

All chromosome-level *Zea mays* assemblies available in NCBI in August 2024 were retrieved (Supplementary Table S1). For all analyses one assembly per cultivar was retained, keeping the assembly with the fewest gaps, or for B73 the NAM5 reference, which yielded a panel of 57 inbred lines and one *Z. mays* subsp. *parviglumis* accession (Ames21814) as outgroup. The panel comprises 37 genomes of American, 13 of Asian, four of African and four of European origin. All 58 assemblies are of comparable completeness (BUSCO embryophyta_odb10 complete 94.7–98.4%, median 98.0%; Supplementary Table S2). The panel is not a sample of maize diversity but the complete set of chromosome-level assemblies available at the time, one per cultivar. With 58 genomes it is about twice the size of the NAM founder pangenome (Hufford et al. 2021) and covers the main temperate and tropical breeding groups (Section 2.2), but it is dominated by North American and Chinese breeding lines. The bubbles of the graph therefore catalogue the structural variation that segregates among these lines; every additional genome can add bubbles, and the complexity classes defined below are relative to this panel.

The number of distinct *k*-mers per assembly, counted with KmerGenie for 21 *≤ k ≤* 121 (Methods 3.2), varied little with *k* within each group of origin, between 0.45 and 0.9 *×*10^6^, and were highest in teosinte at eight of the eleven *k* values (1.1–1.3 *×*10^6^ at *k* = 31, 41 and *k ≥* 71; Supplementary Figure S1). The *k*-mer counts were used to choose the *k*-mer size (*k* = 81) for the alignment-free comparison below.

### 2.2 Alignment-free comparison recovers heterotic groups across sequencing projects

Using *k* = 81, pairwise Jaccard similarities between the 58 genomes were computed with sourmash and clustered by average linkage (Figure 1). The pedigrees and heterotic-group assignments of most lines in the panel are documented, in particular those of the 26 NAM founders, which were chosen to span the temperate, tropical, sweet corn and popcorn germplasm of maize (Flint-Garcia et al. 2005; McMullen et al. 2009); if the *k*-mer similarity reflects ancestry, lines of the same group should cluster together regardless of the project that sequenced them. The teosinte accession was the most distant genome. Within maize, the clusters followed the documented groups: the heterotic groups of the NAM founders (Flint-Garcia et al. 2005; McMullen et al. 2009), the stiff-stalk pool (Bornowski et al. 2021), the Chinese founder lines (Wang et al. 2023) and the European Flints (Haberer et al. 2020). B73 formed one clade with B84, LH145 and NKH8431, three of the stiff-stalk lines sequenced by Bornowski et al. (2021), with the BSSS-derived line B104 (Manchanda 2022), and with LH244 and A632. Mo17, the representative of the Lancaster Sure Crop group (Sun et al. 2018), grouped with the Iodent line PH207 (Hirsch et al. 2016), with PHB47 and PHJ40, and with the Chinese lines Jing724, Xu178 and LT2357. The tropical NAM founders, the CIMMYT lines (CML), Ki3, Ki11, Tzi8, NC350, NC358 and Tx303, formed one clade together with M162W, Mo18W, S37 and CIMBL55. The four European Flint lines clustered with the sweet corn founders P39 and Il14H and with Ia453-sh2. Among the Chinese founder lines, Zheng58 grouped with Ye478, from which it was derived (Wang et al. 2023), and Jing92 and Dan340 grouped with Oh43. TPD BC8S3 clustered with W22. Because breeding lines are mosaics of their ancestors, the Jaccard similarity was also computed per chromosome, from one MinHash sketch per chromosome of every assembly, to ask whether every chromosome carries the same relatedness as the whole genome (Methods 3.2; the union of the ten sketches reproduces the whole-assembly similarities of Figure 1, *r* = 0.998). Every chromosome recovers the genome-wide structure in outline but not in detail. The pairwise distances of a chromosome correlate with the genome-wide distances at Mantel *r* = 0.77 (chromosome 10) to 0.93 (chromosome 1; all *p* = 0.001; the same at *k* = 21), longer chromosomes agreeing better (*ρ* = 0.67 over the ten chromosomes), and the trees of the chromosomes have a cophenetic correlation of 0.68–0.92 with the genome-wide tree, whereas the nearest neighbour of a genome is the same on a chromosome as genome-wide for only 26–52% of the genomes (Supplementary Figure S6a). The chromosomes differ in divergence: the mean distance between genomes of different PCA groups ranges from 0.69 (chromosomes 4 and 5) to 0.74 (chromosome 9), and that within groups from 0.66 to 0.71, in parallel. This ordering follows neither the subgenome composition of a chromosome, which ranges from almost entirely maize1 (chromosomes 1, 3 and 7) to almost entirely maize2 (chromosomes 4 and 8) in the assignment of Walsh et al. (2020) (Spearman *ρ* = 0.02), nor, beyond a weak trend, its share of high-complexity bubbles (*ρ* = 0.49, *p* = 0.15; Supplementary Figure S6b, c). Where the chromosomes do differ is in the relatedness of individual genomes. Expressing the distance of a pair on each chromosome relative to its mean over chromosomes, 33 of 570 genome *×* chromosome combinations deviate from the genome’s own group by more than two standard deviations, and 30 of them, in 20 of the 31 genomes of the temperate group, lie in the stiff-stalk, Lancaster and Chinese breeding lines of cluster 1, against two in the tropical and one in the Flint group (Supplementary Figure S6d, Supplementary Table S15). The strongest cases are pedigree relatives whose chromosomes are shared by descent or replaced. TPD BC8S3, a line backcrossed eight times and selfed three times that by its name and origin carries the Teosinte Pollen Drive haplotype, a *Zea mays* subsp. *mexicana* segment on chromosome 5 (Berube et al. 2024), is on average 0.13 distant from W22 but 2.8 times that on chromosome 5 and half of it on chromosome 7; LH244 is nearest to B73 genome-wide, but its distance to B73 ranges from 0.35 times its mean over chromosomes on chromosome 8 to 1.9 times on chromosome 3; and NKH8431, nearest to B73 genome-wide, is nearest to PH207 on chromosome 9 and to A632 on chromosome 1. The chromosome-level distances thus resolve the pedigrees of the temperate lines into chromosomes shared by descent and chromosomes that come from elsewhere, whereas the tropical lines, which are not derived from one another, are related uniformly across their chromosomes.

**Fig. 1.**
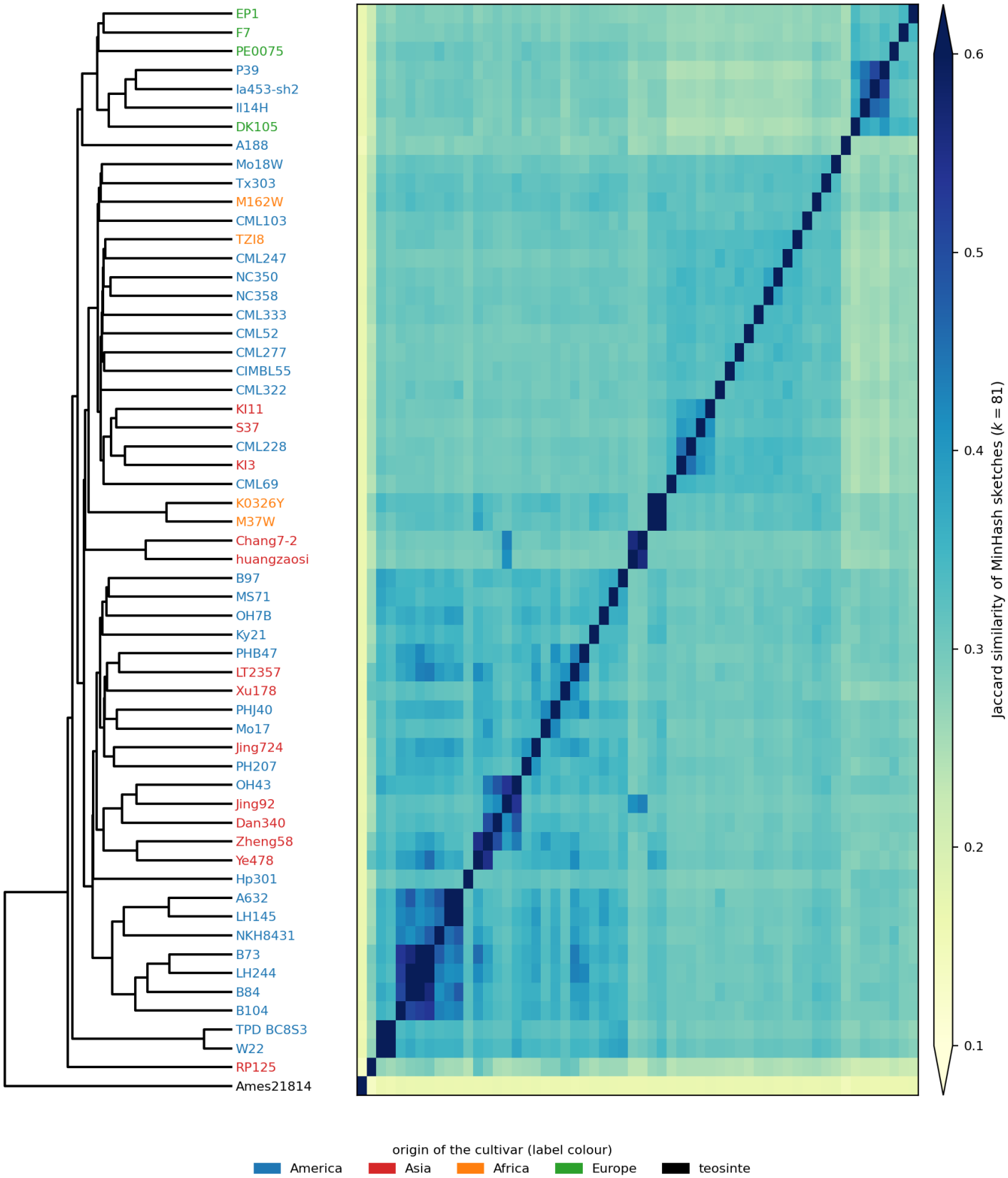
Average-linkage clustering and Jaccard similarity matrix (*k* = 81, scale capped at 0.6) of the 58-genome panel. Labels give the cultivar and are coloured by its continent of origin.

Principal component analysis of the 284,992 SV genotypes gave the same picture (Figure 2a). The first two components explained 16.4% and 4.6% of the variance, and K-means on the component scores again separated three groups, numbered as in Figure 2a: cluster 1, a temperate group of 31 genomes containing the stiff stalk, Lancaster and non-stiff-stalk lines together with the Chinese founder lines, K0326Y and M37W; cluster 2, a tropical group of 19 genomes containing the CIMMYT lines, Ki3, Ki11, Tzi8, M162W, NC350, NC358, Tx303, Mo18W, Hp301, A188 and CIMBL55; and cluster 3, a third group of eight genomes separated along the second component that comprises the four European Flint lines, W22, LH244, RP125 and the teosinte accession. The proportion of missing SV calls per assembly (median 2.8%) was unrelated to the component scores (*r* = *−*0.18 with PC2), so this structure is not driven by call rate. ADMIXTURE was run for *K* = 2 to 9 with ten-fold cross-validation; the cross-validation error was lowest at *K* = 2 and rose monotonically with *K*, and *K* = 3, the number of groups identified by the PCA, is presented (Figure 2b). The three ancestries correspond to a stiff stalk and Lancaster ancestry that dominates 27 genomes led by B73, PH207 and Mo17; a tropical ancestry that dominates 20 genomes, the CIMMYT lines, Ki3, Ki11, Tzi8, NC350, NC358, S37, CIMBL55 and teosinte; and a third ancestry that dominates 11 genomes containing Oh43, W22, A188, the Chinese lines Jing92, huangzaosi, Chang7-2 and Dan340 and the European Flints EP1 and F7. Seventeen genomes carry more than 10% of a second ancestry; the most admixed are M162W, B97, Zheng58, Mo18W, K0326Y, Ky21, A188, M37W and F7, lines whose pedigrees combine temperate with tropical or Flint germplasm. Across *K* (Supplementary Figure S2), *K* = 2 separates a tropical from a temperate group, *K* = 3 splits the temperate group into the stiff-stalk and Lancaster genomes and the third group of the PCA around Oh43, W22 and the European Flints, and *K ≥* 4 subdivides these groups further without support from the cross-validation error. Assemblies produced by the same project are distributed across the three ancestries according to their pedigree, as expected for genotype-driven structure.

**Fig. 2.**
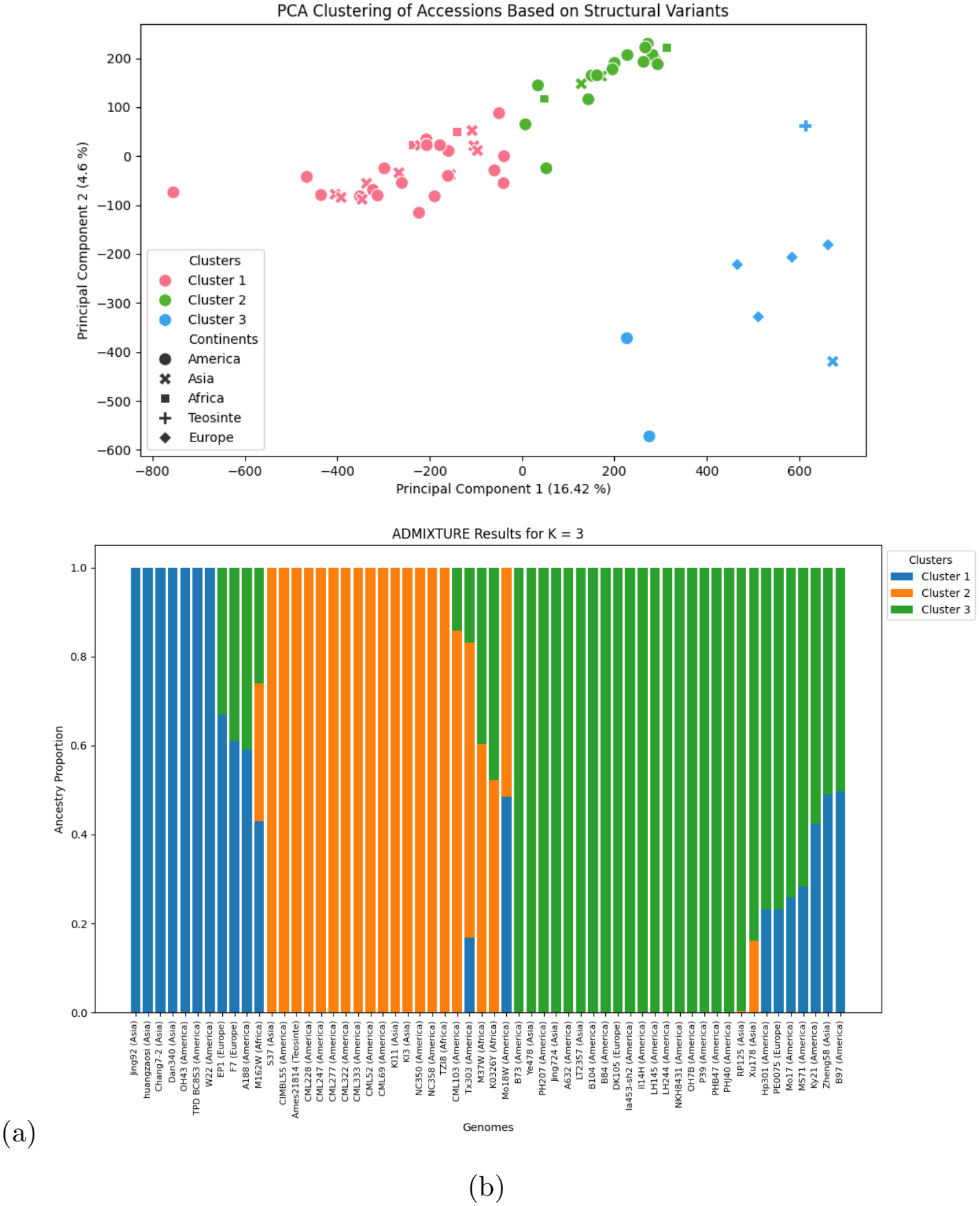
Population structure of the 58-genome panel from the SV genotypes. (a) Principal component analysis; colours give the K-means cluster (*K* = 3 by the elbow method), marker shapes the continent of origin of the cultivar, with the teosinte accession shown separately. (b) ADMIXTURE ancestry proportions for *K* = 3, the number of groups identified by the PCA; each bar is one genome, labelled with the cultivar and its continent of origin and ordered by major ancestry and membership .

### 2.3 TEs Drive Hotspots of Structural Variation

To identify the role of TEs in producing structural variation, the structural complexity of each bubble was scored first, and the annotated features that occupy the most complex bubbles were identified next. Every bubble of the graph, the region between two reference segments where the walks of the assemblies diverge, was scored by five features taken from the graph itself: the number of segments, the number of possible paths, the shortest and the longest path length in base pairs and the presence of an inversion. A path is a route through the bubble that the links of the graph permit; the walk of an assembly is the path it follows, its SV allele at the bubble. The complexity score *C* of a bubble is the fraction of these five features that lie at or above the median of all bubbles, so it takes the values 0, 0.2, . . . , 1 (Methods 3.4). Of the 287,854 bubbles of the panel graph, 286,798 on the ten chromosomes had more than one path and received a complexity score. The five features are strongly right-skewed (Figure 3): the median bubble had 4 segments (interquartile range 3–8), 2 possible paths (2–5), a shortest path of 7 bp (0–103 bp) and a longest path of 790 bp (185–9,818 bp), but one bubble in ten has 26 or more segments, 70 or more possible paths or a longest path above 42 kb; 97,483 bubbles were pure insertions or deletions (shortest path of length zero) and 204 contained an inversion. The longest path length is bimodal, with one mode near 200 bp formed by the low- and medium-complexity bubbles and one near 9 kb formed by the high-complexity bubbles (Figure 3d). K-means clustering of the complexity score separated three classes with a clear elbow at *K* = 3 (Figure 4a, b, f): 87,253 high-complexity bubbles (mean complexity score 0.80), 86,341 medium-complexity bubbles (0.60) and 113,204 low-complexity bubbles (0.31); the 285,020 reference intervals between bubbles form the highly conserved class. Because high-complexity bubbles are long, they cover 1.50 Gb of the 2.13 Gb reference, whereas low-complexity bubbles cover 22 Mb, medium-complexity bubbles 110 Mb and highly conserved intervals 496 Mb, with all classes interspersed along every chromosome (Figure 4c, d).

**Fig. 3.**
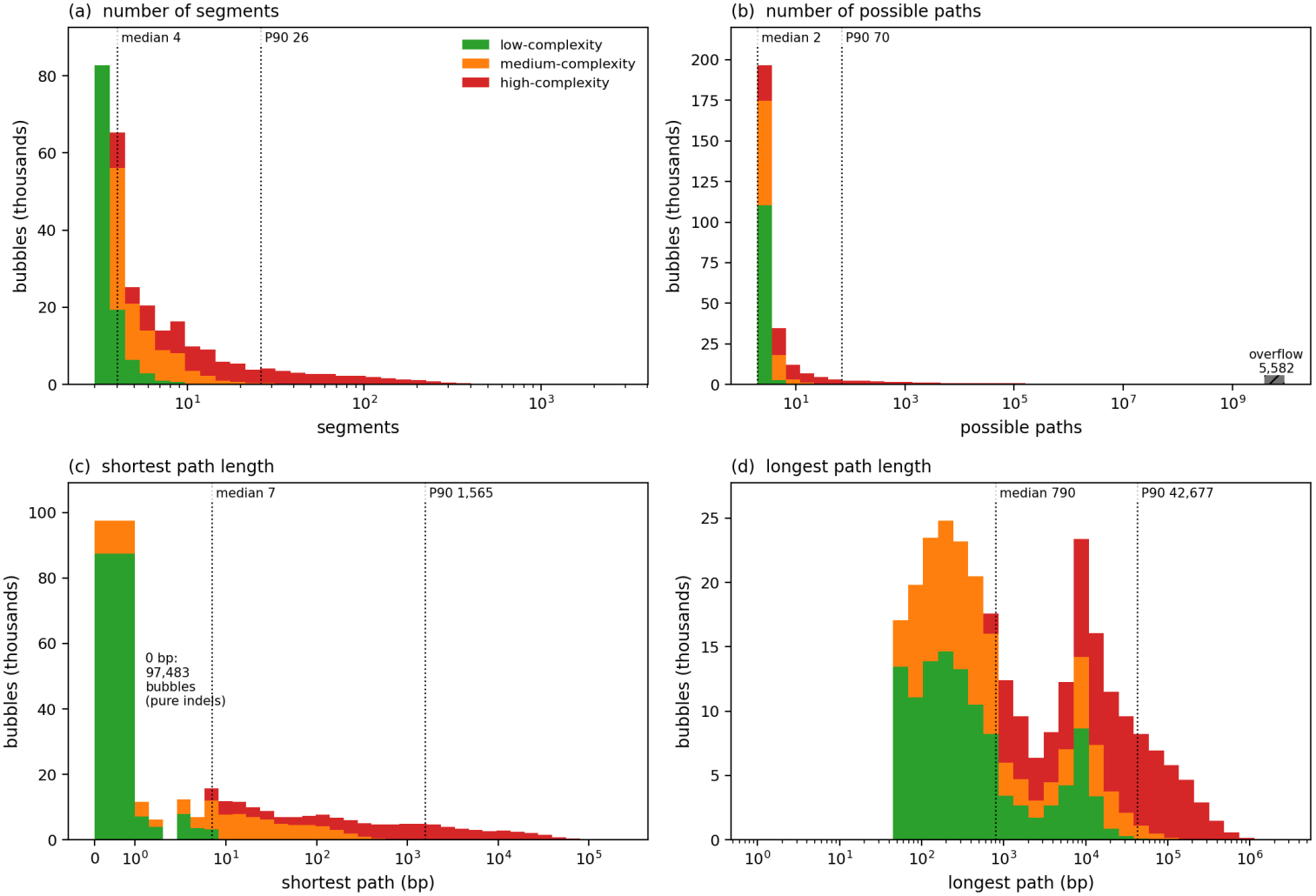
Distribution of the five bubble features over the 286,798 scored bubbles of the ten chromosomes, stacked by complexity class. (a) Number of segments; (b) number of possible paths, the 5,582 bubbles for which gfatools reports an overflow (2^31^ *−* 1) shown as a separate hatched bar; (c) shortest path length, the 97,483 bubbles with a shortest path of 0 bp (pure insertions or deletions) forming the first bar; (d) longest path length. Dotted lines mark the median and the 90th percentile; 204 bubbles contain an inversion (not shown).

**Fig. 4.**
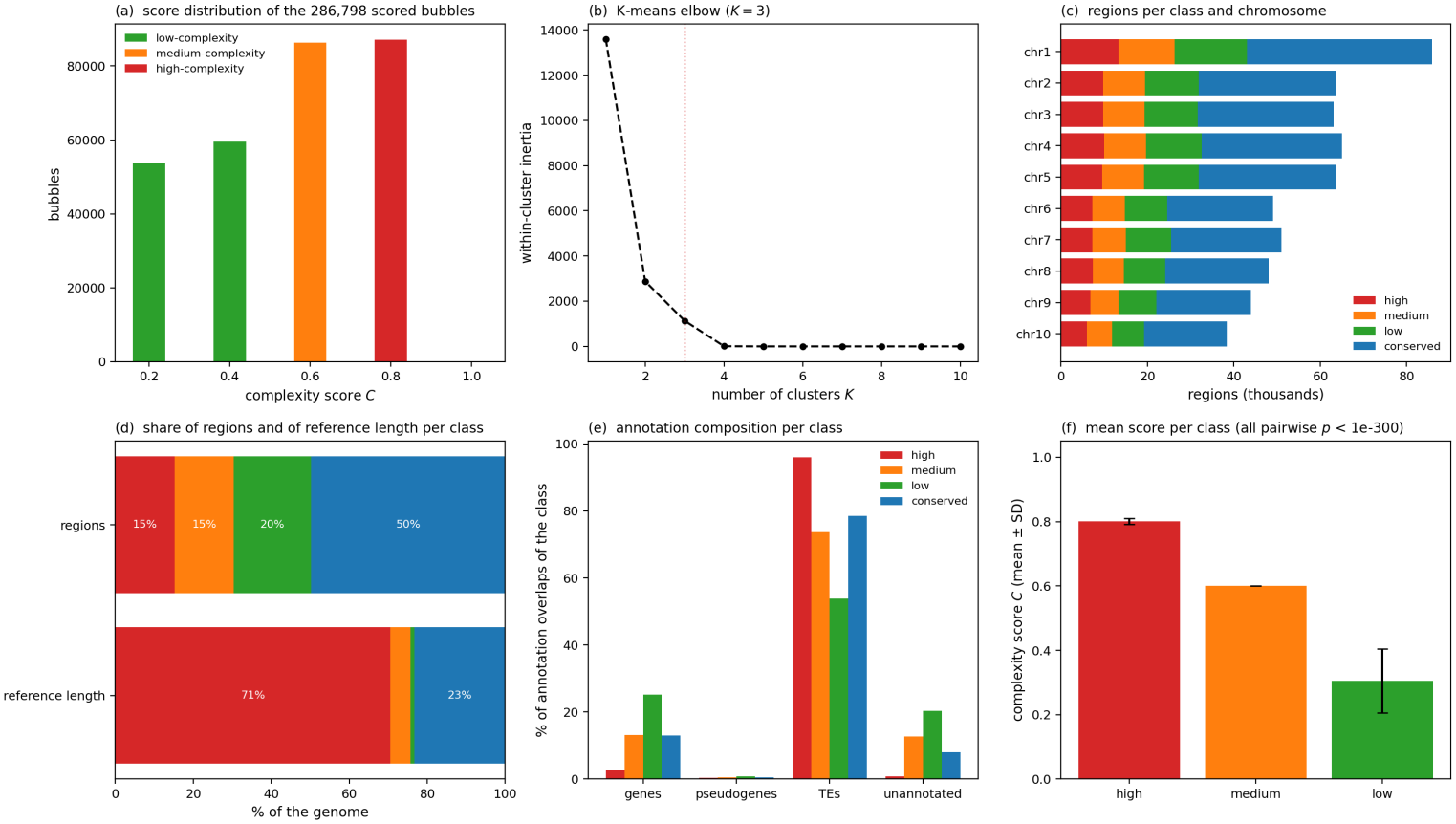
Structural complexity of the 58-genome pangenome graph. (a) Distribution of the complexity score *C* of the 286,798 scored bubbles, coloured by K-means class; (b) within-cluster inertia of K-means for *K* = 1 to 10 (elbow at *K* = 3); (c) number of regions of each complexity class per chromosome, the highly conserved class being the reference intervals between bubbles; (d) share of all regions and of the reference length per class; (e) composition of the annotation overlaps of each class (genes, pseudogenes, transposable elements, unannotated sequence) as a percentage of all overlaps of the class; (f) mean complexity score per class, all pairwise differences significant (Kruskal–Wallis, Bonferroni-corrected *p <* 10*^−^*^300^).

Functional annotation showed a strong partitioning of genomic features between the classes (Figure 4e). TEs account for 96.0% of the annotated overlaps (an overlap being a pair of a region of the class and an annotation record, gene, pseudogene or TE, that share at least one base pair of the reference; Methods 3.7) in high-complexity bubbles compared with 78.6% in highly conserved intervals, whereas genes account for 2.7% of overlaps in high-complexity bubbles but 12.9% in highly conserved intervals and 25.2% in low-complexity bubbles. The composition differs between the four classes far beyond sampling variation (*χ*^2^ test of independence on the 4 *×* 4 table of overlap counts, four annotation categories by four classes: *χ*^2^ = 290,388, 9 degrees of freedom, *p <* 10*^−^*^300^). Nevertheless, 25,593 genes are located, wholly or in part, in at least one high-complexity bubble; 13,958 of them lie in no other class, while 5,238 genes extend over all four classes. Among TE superfamilies and TE-associated features of the MaizeGDB annotation, target site duplications (the short direct repeats that flank a TE insertion, annotated as separate records), long terminal repeats, CACTA, Mutator and Copia elements fall predominantly into high-complexity bubbles (61–78% of their overlaps), whereas knobs, RTE LINEs, rDNA spacers, centromeric repeats, LINE elements, subtelomeric and low-complexity repeats are the only categories whose overlaps fall mainly into highly conserved intervals (41–61%; Supplementary Table S3). The 13,958 genes found only in high-complexity bubbles are enriched for 36 GO terms (Supplementary Table S4). The strongest enrichments are deSUMOylase activity, DNA recombination, repair and replication, nucleosome and chromatin constituents, transposition and transposase activity (3.9- to 4.5-fold) and meristem development; defence- and stress-related functions follow (glutathione transferase, peroxidase and serine-protease inhibitor activity, response to wounding and to oxidative stress). The 5,700 genes found only in highly conserved intervals are enriched for 15 terms, led by DNA-binding transcription factor activity and regulation of transcription, followed by the exocyst, structural constituents of the ribosome, cellulose biosynthesis and antiporter activity.

### 2.4 Windows with Sweep-Like Frequency Spectra Carry Simpler, TE-Associated Bubbles

To ask whether structurally complex regions are the targets of recent hard selective sweeps, the type of selection that a frequency-spectrum scan detects, the frequency spectrum of an independent SNP panel, which does not depend on the graph, was scanned and the bubbles of its two tails were compared with the rest of the genome. The test rests on the genealogy that each kind of selection leaves at a locus: a hard sweep leaves at a locus only the lineages that carry the favoured allele, so that the SNPs around it show an excess of rare alleles (negative Tajima’s *D*) and a graph built from assemblies retains few distinct walks there, whereas polymorphism maintained over long periods, by balancing selection or by population subdivision, has the opposite effect on both (coalescent simulations below). Tajima’s *D* and nucleotide diversity (*π*) were computed from 38.5 million SNPs of the Maize 282 association panel (277 inbred lines, 34 of which are in the 58-genome panel; Methods 3.1), lifted to Zm-B73-REFERENCE-NAM-5.0 coordinates and summarised in 10-kb windows (Methods 3.5). Of the 213,190 windows, 135,814 held at least 50 SNPs and were assessed. The 6,791 windows in the lowest 5% of *D* (*D ≤ −*1.97; median *−*2.12), which show an excess of rare alleles expected after a selective sweep, were labelled sweep-like; the 6,791 windows in the highest 5% (*D ≥* 2.15; median 2.50), which show the excess of intermediate-frequency alleles produced by balancing selection or by population structure, were labelled high-*D*; the remaining 122,232 assessed windows form the background (Figure 6a, Supplementary Table S5). Both tails lie far outside the range of neutral demography. Coalescent simulations of 277 genomes were run under the domestication bottleneck and growth of Beissinger et al. (2016) and under ten variants of it: a constant population, shallower, deeper or longer bottlenecks, a split into temperate and tropical demes, four-fold lower or higher recombination and SNPs thinned to the HapMap density. Under every model, fewer than 1% of 10-kb windows fall below the lower threshold and fewer than 2% above the upper one. The simulated distributions of *D* are also narrower, between a third and two thirds as wide as the empirical one (standard deviation 0.37–0.87 versus 1.29; Supplementary Table S12, Supplementary Figure S3). No neutral model reproduces the bulk of the empirical distribution, which is centred near zero rather than at the positive values that a bottleneck followed by growth predicts, so the thresholds remain empirical, and the analysis compares the bubbles between the extremes of the frequency spectrum rather than testing individual windows. Sweep-like windows have a quarter of the nucleotide diversity of the background (median *π* 7.8 *×* 10*^−^*^4^ versus 3.0 *×* 10*^−^*^3^), are more often pericentromeric (43% versus 23%), lie in regions of low recombination (median 0.05 versus 0.26 cM/Mb) and less often overlap a gene (18% versus 31% of windows). High-*D* windows have twice the background diversity (6.3 *×* 10*^−^*^3^), are not enriched near centromeres (23%) and overlap a gene in 23% of cases.

Neither tail is depleted of structural variation: 54.6% of sweep-like, 55.0% of background and 51.8% of high-*D* windows contain a bubble. The bubbles differ in kind, and in opposite directions in the two tails. In sweep-like windows they are simpler: the mean complexity per bubble is 0.50 versus 0.60 (Mann–Whitney *U* , *p* = 7 *×* 10*^−^*^82^), 23.6% of their bubbles are high-complexity and 50.2% low-complexity bubbles, compared with 30.6% and 39.2% in the background (Figure 6b, d). In high-*D* windows the bubbles are more complex: 37.2% are high-complexity and 31.6% low-complexity bubbles (*p* = 3*×*10*^−^*^52^ for the fraction of high-complexity bubbles per window). Sweep-like windows carry more bubbles that overlap a TE annotation (TE-overlapping bubbles; the bubble may contain the TE or lie within it) than the background (77.7% versus 58.3%) with longer alternative paths (median longest path 1,873 versus 743 bp): the structural variation that persists in sweep-like regions consists mainly of large TE presence–absence variants with few paths, whereas high-*D* regions retain multi-path bubbles. With all SNPs, high-*D* windows also show a raised TE share and longer paths (67.2% and 1,059 bp), but this excess disappears when paralog-like SNPs are removed from the scan (below) and is not interpreted. These differences hold within quartiles of SNP count and of recombination rate and in pericentromeric and chromosome-arm windows alike, and they do not depend on the window size of the scan (Supplementary Table S8: at 100 kb the share of high-complexity bubbles is 23.1%, 30.9% and 35.4% in sweep-like, background and high-*D* windows). The TE overlaps of the bubbles in sweep-like windows are dominated by Gypsy (28.6% versus 18.3% of overlaps) and Copia LTR retrotransposons, whereas the PIF/Harbinger, hAT, Tc1/Mariner and Mutator TIR transposons and Helitrons are depleted to 0.5–0.6 of their background share; the superfamily composition of high-*D* windows is close to the background (Figure 6c).

The same ordering appears when the SNPs themselves are grouped by the interval they fall in (Supplementary Table S10). Pooled over the genome, the SNPs inside high-complexity bubbles have a positive Tajima’s *D* (0.25, block-bootstrap 95% interval 0.20–0.30), those inside medium- and low-complexity bubbles a negative one (*−*0.16 and *−*0.25), and those in conserved intervals 0.20. Nucleotide diversity is 2.6-fold higher in conserved intervals than inside bubbles (5.0 *×* 10*^−^*^3^ versus 1.5–1.9 *×* 10*^−^*^3^ per bp), with 35 SNPs per kb in conserved intervals and 11–13 per kb inside bubbles; part of this gap reflects the poorer mappability of short reads in the TE-rich sequence of the bubbles.

The SNPs inside bubbles also carry the marks of collapsed paralogs (sequences present in two copies in a line but in one copy in the reference, so that reads from both copies map to the same site and an inbred line appears heterozygous there) and residual heterozygosity (true heterozygosity that remains after inbreeding), detected from the call rate, the heterozygote frequency and the Panzea DUP flag of each site (Methods 3.5). SNPs inside high-complexity bubbles are called in fewer lines than SNPs in conserved intervals (mean 242 versus 254 of 277), have more heterozygous calls (3.0% versus 2.2% of the calls) and are more often flagged as paralog-like by Panzea (DUP, heterozygote frequency above 3% among the 916 taxa of HapMap 3.1.1: 11.9% versus 8.4% of the sites; Figure 5a). The ordering of the pooled *D* among the four classes, with high-complexity bubbles and conserved intervals above medium- and low-complexity bubbles, survives the removal of these sites, whereas its absolute values do not: without the DUP-flagged sites, *D* is *−*0.25 inside high-complexity bubbles, *−*0.20 in conserved intervals and *−*0.66 and *−*0.68 inside medium- and low-complexity bubbles, and every filter computed on the 277 lines themselves (call rate, heterozygosity) shifts all classes downward, because a heterozygous call in an inbred line occurs at sites where both alleles are common (Figure 5b). The results summarised in Supplementary Table S10 therefore suggest that the SNPs inside low- and medium-complexity bubbles are skewed towards rare alleles relative to conserved sequence and those inside high-complexity bubbles are not; the sign of *D* itself is not interpreted. At the window level, the paralog signal affects the high-*D* tail but not the sweep-like one: *D* rises with the share of DUP-flagged SNPs in a window (Spearman *ρ* = 0.34) but is unrelated to the share of the window covered by bubbles (*ρ* = 0.04), the windows with the most DUP-flagged SNPs enter the high-*D* tail six times more often than those with the fewest, and the sweep-like windows are concentrated among the windows with the fewest (Figure 5c). Repeating the scan without the 4.0 million DUP-flagged sites keeps 65% of the windows of each tail and leaves the bubble contrast unchanged: the sweep-like windows keep their lower share of high-complexity bubbles and their higher share of TE-overlapping, long-path bubbles, whereas the TE excess of the high-*D* windows falls to the background (Figure 5d; Supplementary Table S14). Removing in addition the sites with heterozygous calls in more than 3% of the lines gives the same result.

**Fig. 5.**
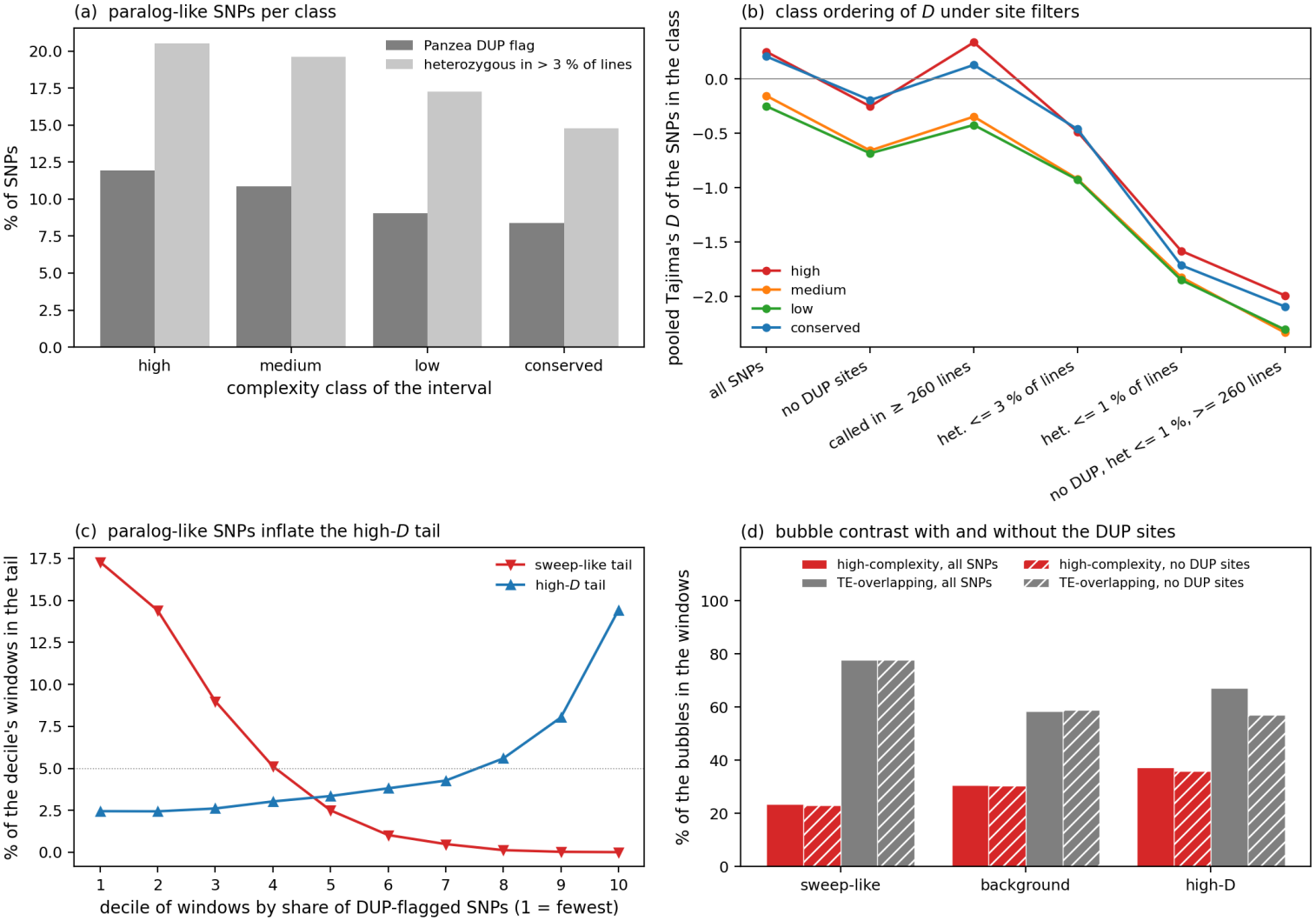
Paralog-like SNPs and the frequency-spectrum scan (Methods 3.5). (a) Share of the 282-panel SNPs flagged as paralog-like by Panzea (DUP) and share with heterozygous calls in more than 3% of the lines, by complexity class of the interval containing the SNP. (b) Pooled Tajima’s *D* of the SNPs of each class with all sites and after each site filter. (c) Share of the windows of each decile of the DUP-flagged share that fall in the sweep-like and in the high-*D* tail (dotted line: the 5% expected if the tails were independent of the decile). (d) Share of high-complexity and of TE-overlapping bubbles in sweep-like, background and high-*D* windows in the main scan (all SNPs) and in the scan without the DUP-flagged sites.

**Fig. 6.**
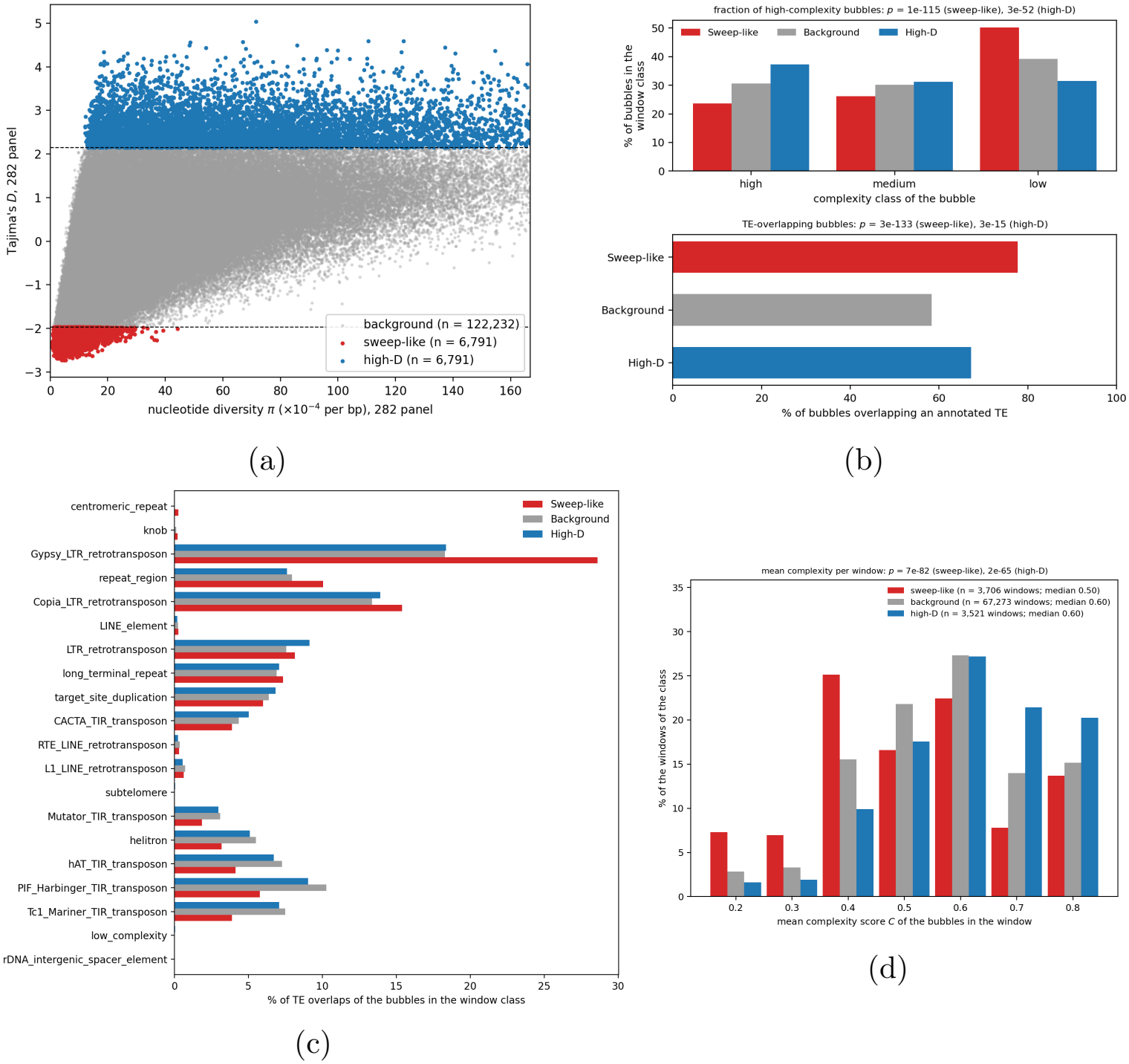
Frequency-spectrum scan of the Maize 282 panel and the bubbles of the pangenome graph. (a) Nucleotide diversity *π* and Tajima’s *D* of the 135,814 10-kb windows with at least 50 SNPs; the 6,791 windows below the lower dashed line (lowest 5% of *D*) are sweep-like, the 6,791 above the upper line (highest 5%) high-*D*. Under the neutral demographic models, fewer than 1% of simulated windows fall below the lower line and fewer than 2% above the upper one; *π* tracks SNP density at this resolution (Spearman *ρ* = 0.83 with the number of SNPs per window) and was not used as a criterion. (b) Complexity classes of the bubbles in sweep-like, background and high-*D* windows, and the share of bubbles overlapping an annotated TE. (c) TE superfamilies as a percentage of all TE overlaps of the bubbles in each window class, ordered by their enrichment in sweep-like windows. (d) Distribution of the mean complexity score of the bubbles per 10-kb window for the windows of each class that contain at least one bubble, as a percentage of the windows of the class; two-sided Mann–Whitney *U* tests of each tail against the background.

Because the 282 panel contains tropical and temperate lines, positive *D* can arise from population structure alone. This was addressed in two ways. First, by simulation: under the two-deme models, a temperate and a tropical deme separated 4,000 or 8,000 generations ago and sampled as in the panel, structure alone places at most 0.1% of the windows above the upper threshold, against the 5% observed. Second, empirically, by asking whether the tails of the full panel survive within one group. The lines were grouped for this by PCA and K-means on thinned chromosome-1 genotypes (26,643 SNPs, every 150th site with minor allele frequency *≥* 0.05; Methods 3.5), which separate 89 tropical lines (the cluster containing CML103) from 188 temperate lines (all other lines), and the scan was repeated within the 188 temperate lines: 72% of the sweep-like and 70% of the high-*D* windows of the full panel are in the same tail within the temperate lines, and the bubble differences are unchanged (sweep-like: 25.3% high-complexity and 76.5% TE-overlapping bubbles; high-*D*: 36.4% and 66.6%; background 30.6% and 58.3%; Supplementary Table S11). Supplementary Figure S7 maps the two tails of *D* and the density and complexity of the bubbles along the ten chromosomes. It is meant to show where the tails lie and whether bubble complexity follows them at the megabase scale: *D* is depressed around the centromeres, the two tails are scattered along the arms, and the share of high-complexity bubbles varies on a scale of megabases rather than following individual peaks of *D*; the association between the tails and bubble complexity is a shift of the distribution of the mean bubble complexity per window, towards lower values in sweep-like and higher values in high-*D* windows (Figure 6d), not a correlation visible along the chromosome.

The same contrast was then sought in the frequency spectrum of the graph itself. Each bubble is a locus and the walk of an assembly through it is its allele, so that the walks of the 58 genomes give a frequency spectrum of SV alleles that shares no input with the 282 panel (Methods 3.5). Bubbles in sweep-like windows realise fewer distinct walks than bubbles in background windows (3.1 versus 4.0 per bubble; Mann–Whitney *U* , *p* = 2*×*10*^−^*^193^), their minor walk is carried by at most three genomes in 64.6% of the bubbles against 32.2%, and 35.7% of their non-reference walks are singletons against 16.4%. Bubbles in high-*D* windows show the opposite, 4.3 walks per bubble, a minor walk carried by at least ten genomes in 60.6% of the bubbles against 43.6%, and 10.2% singletons (Supplementary Figure S5; all contrasts *p <* 10*^−^*^40^). The excess of rare SV alleles and the loss of walks in sweep-like windows, and the excess of intermediate-frequency walks in high-*D* windows, are thus visible in the assemblies themselves. Missing walk calls, which can arise from assembly gaps or residual heterozygosity, are not enriched in the complex bubbles (2.6%, 2.8% and 3.4% of the genomes in high-, medium- and low-complexity bubbles). Coalescent simulations of completed sweeps indicate which kind of sweep produces this pattern, a depressed *D* together with a loss of walks (Supplementary Table S13, Supplementary Figure S4). A hard sweep, which fixes a new mutation, brings Tajima’s *D* of the SNPs among 277 genomes to *−*2.0 to *−*2.2 within 10 kb of the selected site (the median of the sweep-like tail is *−*2.12) and reduces the number of distinct haplotypes among 58 genomes to a third of the neutral value over about 100 kb, whether structural mutations arise at 0.1, 1.2 or 12 per 10-kb window and 4*N* generations, because the mutation rate sets the number of walks and the genealogy sets the proportion that a sweep removes. A soft sweep from standing variation, an allele already at a frequency of 5% in the population when selection begins, leaves *D* near zero and removes a fifth of the haplotypes at most, and one from an allele at 20% leaves no trace in either statistic. Within the limits of these simulations, a single population, one selection coefficient and sweeps completed at or shortly before sampling, the sweep-like tail of the scan therefore captures hard or nearly hard sweeps, whereas soft sweeps from common standing variation are invisible to it. The boundary between the two is gradual and depends on the starting frequency, so the simulations bound the sensitivity of the scan rather than classify the sweeps behind individual windows.

The 1,092 genes overlapping sweep-like windows (Supplementary Table S6; 233 with a functional description) are enriched for six GO terms (Supplementary Table S7), among them strictosidine synthase activity (6 genes, 18-fold), the CCR4–NOT complex and embryo development ending in seed dormancy; 1,635 genes overlap high-*D* windows.

### 2.5 Structural Variation and Gene Expression

Does the structural context of a gene influence levels and patterns of expression? If TE-rich, structurally variable surroundings disrupt or silence genes, genes confined to high-complexity bubbles should be expressed more narrowly and at lower levels than genes in conserved intervals, and the SV allele a genome carries at a bubble should affect the expression of the gene inside it. This was asked first with the B73 developmental atlas (Walley et al. 2016), Expression Atlas E-GEOD-50191, (23 tissues and stages; Methods 3.8). Genes that lie only in high-complexity bubbles are expressed in fewer tissues than genes that lie only in conserved intervals (median 8 versus 18 of 23 tissues) and at lower levels (median maximum TPM 16 versus 40; both *p <* 10*^−^*^90^), and only 10% of them are detected in every tissue, against 19% of the conserved-only genes (Figure 7a, b). Genes that span all four classes, typically long genes (median length 6.7 kb, against 1.5 kb for the genes confined to a single class), are the most broadly expressed (median 22 tissues). Genes confined to high-complexity bubbles are also under-represented in the expression data: only 41% of them have a Zm00001eb gene model in the MaizeGDB annotation, against 67% of the conserved-only genes. The genes without a MaizeGDB model are NCBI RefSeq gene models that the MaizeGDB annotation does not call; their concentration in TE-rich bubbles suggests that many are TE-derived or recently duplicated gene models of uncertain status rather than conserved genes.

**Fig. 7.**
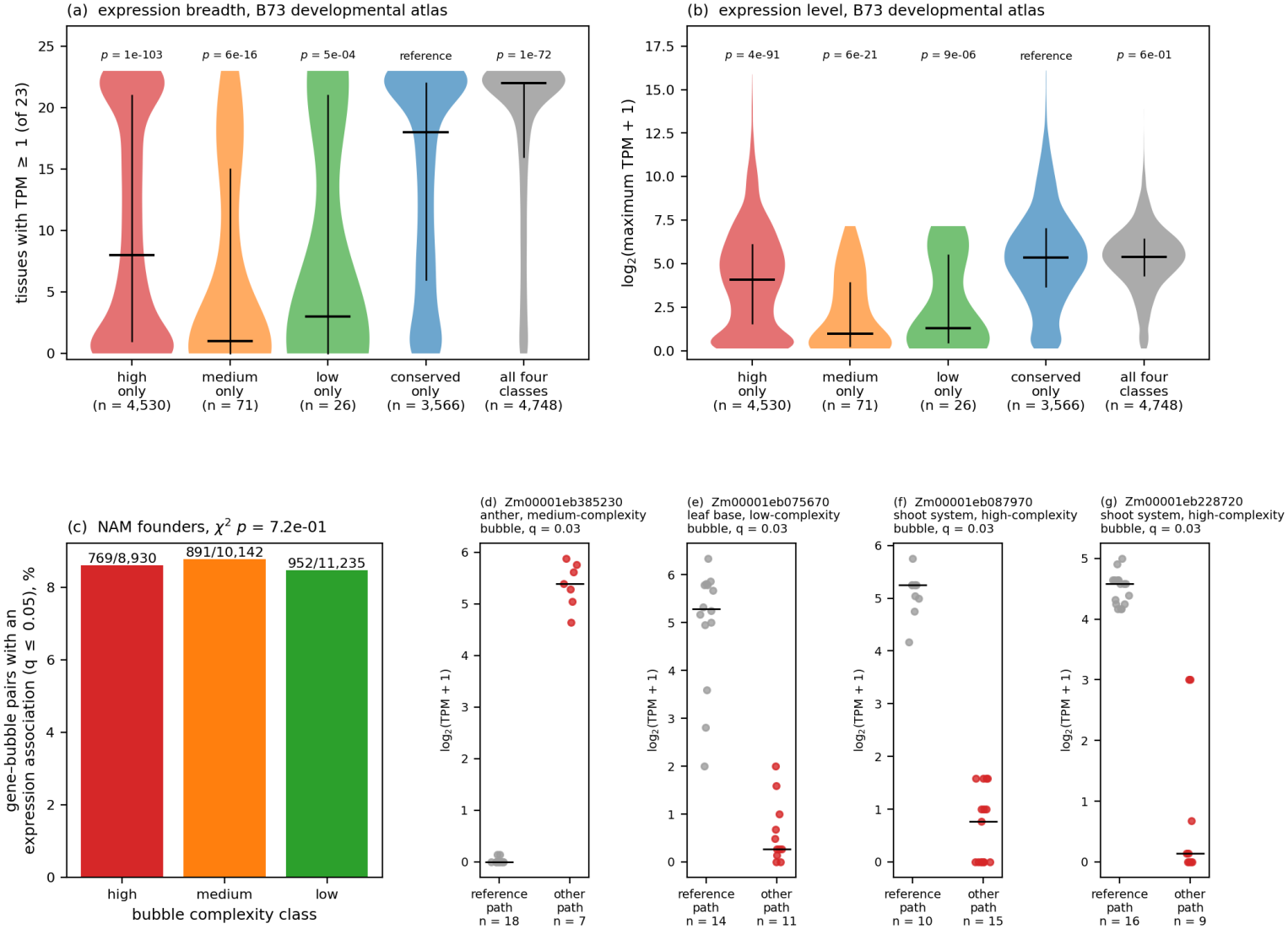
Structural context, structural genotype and gene expression. (a, b) Expression in the B73 developmental atlas (E-GEOD-50191, 23 tissues and stages) of the genes that overlap only high-, only medium- or only low-complexity bubbles, only conserved intervals, or all four classes: (a) number of tissues with TPM *≥* 1, (b) maximum TPM; violins show the distribution, the horizontal and vertical bars the median and the quartiles, *n* is the number of genes quantified in the atlas, and *p* is the two-sided Mann–Whitney *U* test of each set against the conserved-only set. (c–g) Expression of the NAM founder lines (E-MTAB-8633, ten tissues) by their walk through the bubbles that overlap a gene: (c) percentage of gene–bubble pairs in which expression differs between the founders carrying the reference path and those carrying another path (*q ≤* 0.05), per complexity class of the bubble, with the number of significant and tested pairs; (d–g) four example gene–bubble pairs with a difference of more than four-fold; each dot is one NAM founder, showing log_2_(TPM + 1) of that gene in the tissue with the strongest difference, with the number of founders in each path group; bars mark the medians.

Whether the walk of a genome through a bubble affects the expression of the gene in it was then asked with the 25 NAM founder lines, which are in the graph and have RNA-seq from ten tissues (E-MTAB-8633; Hufford et al. 2021). For every gene that overlaps a bubble, the founders carrying the reference path were compared with those carrying another path, tissue by tissue; a pair was called associated when log_2_ expression differed between the two groups in at least one tissue after Bonferroni correction over tissues and Benjamini–Hochberg correction over pairs (Methods 3.8). Of 30,307 testable gene–bubble pairs, 2,612 (1,707 genes, 12% of those tested) differed in expression in at least one tissue (*q ≤* 0.05; Supplementary Table S9). In most of them (72%) expression was lower in the founders with the non-reference path; the median difference was 0.7 log_2_ units, and 161 pairs differed more than four-fold (Figure 7c–g). The rate of such associations was the same for high-, medium- and low-complexity bubbles (8.6%, 8.8% and 8.5%; *χ*^2^ *p* = 0.72) and slightly higher for bubbles that overlap a TE (9.3% versus 8.1%). The strongest differences were most often in the inflorescences, root and anther. In short, for one gene in eight that overlaps a bubble, expression differs between the founders that carry the reference path through that bubble and the founders that carry another path, and the proportion of genes with such a difference does not depend on the complexity of the bubble.

## 3 Methods

### 3.1 Data Acquisition and Assembly Panel

All *Zea mays* genome assemblies were downloaded from NCBI with the datasets command-line tool (O’Leary et al. 2024) in August 2024 and restricted to assemblies at chromosome level, which yielded 65 assemblies. These assemblies originate from the NAM founder project (Hufford et al. 2021), the CAAS founder inbred line project (Wang et al. 2023), the European Flint project (Haberer et al. 2020), the DOE JGI stiff-stalk project (Bornowski et al. 2021) and individual genome publications (Lin et al. 2021; Sun et al. 2018; Springer et al. 2018; Hirsch et al. 2016; Tian et al. 2023; Nie et al. 2021). Assembly quality was assessed with QUAST and BUSCO v5.5.0 (embryophyta_odb10 lineage). Where a cultivar was represented by more than one assembly, the assembly with the fewest gaps (Ns per 100 kbp) was retained, with the exception of B73, for which the Zm-B73-REFERENCE-NAM-5.0 reference was kept and B73 RefGen_v4 and B73_Ab10 were excluded. The resulting non-redundant panel of 58 genomes (57 inbred lines and one teosinte accession) was used for all analyses. The source of every assembly, its cultivar name and its country of origin were taken from the NCBI assembly and BioSample records. The pangenome graph (Section 3.3) was built from all 65 assemblies and subsequently reduced to the panel. Gene expression was taken from two Expression Atlas data sets (Papatheodorou et al. 2018): the B73 developmental atlas (E-GEOD-50191, 23 tissues and stages; Walley et al. 2016) and the RNA-seq of the 25 NAM founder lines in ten tissues (E-MTAB-8633; Hufford et al. 2021). Signatures of selection were computed from the Maize 282 association panel (Flint-Garcia et al. 2005), a public panel of about 300 inbred lines assembled to represent the diversity of temperate and tropical breeding germplasm, using the HapMap 3.2.1 genotypes (Bukowski et al. 2018) of the 277 lines of the panel available from Panzea (CyVerse Data Commons, DOI 10.7946/P28H0C, folder 282_onHmp321); 34 of these lines are also in the 58-genome panel.

### 3.2 Alignment-free comparison of the assemblies

KmerGenie (v1.7051; Chikhi and Medvedev 2014) was run on every assembly to count distinct *k*-mers for *k* = 21, 31*, . . . ,* 121 bp. Only these *k* values, which KmerGenie evaluates for every assembly before refining around the assembly-specific optimum (the *k* at which the number of distinct genomic *k*-mers estimated from the *k*-mer abundance histogram is largest), were compared between assemblies. A *k*-mer size of 81 bp, close to the median optimum across the panel, was used for the alignment-free comparison. Scaled MinHash signatures (*k* = 81, scaled = 1000) were computed for each assembly and pairwise Jaccard similarities were obtained with sourmash (v4.8.5; Irber et al. 2024), the MinHash approach introduced for genome comparison by Mash (Ondov et al. 2016) and applied here as an alignment-free alternative to whole-genome alignment. The similarity matrix of the 58-genome panel was clustered by average linkage. To ask whether every chromosome carries the relatedness structure of the whole genome, signatures were also computed per chromosome of every assembly (sourmash sketch dna --singleton, one signature per FASTA record; *k* = 81 as above and *k* = 21 as a check; scaled = 1000), and the Jaccard similarity of the 58 genomes was computed for each of the ten chromosomes and for the union of the ten chromosome sketches, which reproduces the whole-assembly similarity of Figure 1. The distance matrix (1*−* Jaccard) of every chromosome was compared with the genome-wide one by a Mantel test (Pearson correlation of the pairwise distances, 999 permutations of the genomes), by the cophenetic correlation of the average-linkage trees, by the share of genomes whose nearest neighbour on the chromosome is the genome-wide nearest neighbour, and by the adjusted Rand index of the three-cluster cut of the chromosome tree against the PCA groups of Figure 2a. To locate chromosome-specific relatedness, the distance of every pair of genomes on a chromosome was expressed relative to the pair’s mean over the ten chromosomes, centred per chromosome so that chromosome-wide differences in divergence drop out, averaged for every genome over the members of its own PCA group, and standardised across genomes per chromosome; combinations with *|z| ≥* 2 are reported. Per chromosome, the mean distances were related by Spearman correlation over the ten chromosomes to the share of the chromosome covered by high-complexity bubbles, to its gene density and to the share of maize1 among its syntenic genes, using the subgenome assignment of Walsh et al. (2020) (B73 RefGen_v4 genes labelled by the method of Schnable et al. 2011 and mapped to the Zm-B73-REFERENCE-NAM-5.0 gene models through the MaizeGDB cross-reference; 10,753 maize1 and 6,182 maize2 genes).

### 3.3 Pangenome Graph Construction and Variant Calling

A pangenome graph was constructed with minigraph (v0.20-r574; Li et al. 2020, option -cxggs: -c for base-level alignment and the preset -x ggs for graph generation from assemblies) from all 65 chromosome-level assemblies, with *Zm-B73-REFERENCE-NAM-5.0* as the backbone and the remaining assemblies added in accession order. Each assembly was then aligned back to the graph with minigraph --call, which reports the walk of that assembly through every bubble. The graph was reduced to the 58-genome panel after the fact rather than rebuilt: every segment introduced by one of the seven excluded assemblies (tag SR) and not traversed by the walk of any retained assembly was removed together with its links (17,000 of 3,963,716 segments), and bubbles were re-extracted from the reduced graph with gfatools (v0.5-r292). The walk calls of the 58 retained assemblies were merged into one VCF with the minigraph toolkit, and bubbles in which no retained assembly carried a non-reference path were discarded, giving a VCF of 284,992 structural variants (SVs) in *Zm-B73-REFERENCE-NAM-5.0* coordinates. This set of graph-defined bubbles and SVs formed the basis of the complexity and population-structure analyses. The graph is stored in the Graphical Fragment Assembly (GFA) format as segments, the sequences, and links between them. A bubble is the set of segments between two segments of the B73 backbone that every route through the graph must enter and leave. A route from the entry to the exit segment that the links of the graph permit is called a path, and the path that a given assembly follows through the bubble its walk: each walk is one of the paths, the walks of the 58 genomes are the SV alleles observed at the bubble, and the reference path is the walk of B73 along the backbone.

### 3.4 Quantification of Genomic Bubble Complexity

Structural complexity was quantified for each pangenome bubble by extracting five features: the number of GFA segments (*S*), total possible paths (*P* ), shortest path length (*L*_short_), longest path length (*L*_long_), and the presence of inversions (*I*). All five are taken from the output of gfatools bubble: *S* is the number of segments between the two backbone segments that bound the bubble; *P* is the number of distinct paths from the entry to the exit segment permitted by the links of the graph, an upper bound on the number of structural haplotypes because each assembly follows one of them (gfatools reports 2^31^ *−* 1 when this number overflows, which affects 5,582 bubbles); *L*_short_ and *L*_long_ are the lengths in bp of the shortest and the longest such path; and *I* is 1 if any segment of the bubble is traversed in reverse orientation. The distribution of the features is given in Figure 3. A normalized complexity score (*C*) was computed for each bubble as:

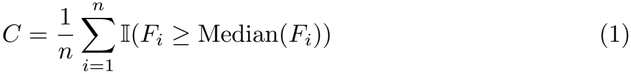

where *n* is the number of features and the indicator function I is defined as:

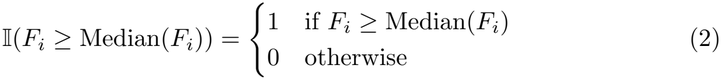

Bubbles located on the ten unplaced contigs of the reference and bubbles with a single path were discarded before scoring. Bubbles were categorized into low, medium, and high complexity classes by K-means clustering of *C* (scikit-learn), with the number of clusters chosen by the elbow method on the within-cluster inertia for *K* = 1 to 10 (kneed; Satopaa et al. 2011). Reference intervals not covered by any bubble were assigned to a fourth class, “highly conserved”. Differences in *C* between the three bubble classes were assessed with pairwise Kruskal–Wallis tests with Bonferroni correction (scipy).

### 3.5 Frequency-Spectrum Scan of the Maize 282 Panel and Its Comparison with the Bubbles

Signatures of selection were taken from an independent SNP data set rather than from the SV genotypes of the graph, so that the statistic and the bubbles it is compared with do not share their input. The rationale is genealogical: at a locus, the walks of the assemblies through a bubble and the SNP alleles of a mapping panel are alleles on the same genealogy, and a sweep, a bottleneck or balancing selection shapes both. The frequency spectrum is measured with the data type for which its theory and null distribution are established, biallelic SNPs in a large sample, and the question is whether the structure of the graph follows it; the frequency spectrum of the walks themselves is then analysed as a check that shares no input with the scan (below). Tajima’s *D* computed from SV genotypes is also inflated by multi-allelic bubbles, because the statistic assumes biallelic sites, and is undefined for most 10-kb windows at the SV density of the panel (1.3 SVs per 10 kb). The HapMap 3.2.1 genotypes of the Maize 282 association panel (277 inbred lines; Panzea, CyVerse Data Commons DOI 10.7946/P28H0C; Flint-Garcia et al. 2005; Bukowski et al. 2018), which are given in B73 RefGen_v3 coordinates, were used. Allele counts of segregating biallelic SNPs with genotype calls in at least 200 lines were extracted with bcftools, and the SNP positions were lifted to Zm-B73-REFERENCE-NAM-5.0 with the Ensembl Plants chain files (RefGen_v3 *→* v4 *→* NAM5; Yates et al. 2022); the 38.5 million SNPs (99.3%) that mapped to the same chromosome were kept. *π* (per bp) and *D* (Tajima 1989) were computed with scikit-allel (Miles and Harding 2016) in non-overlapping 10-kb windows, counting the inbred lines as haploid. Windows with fewer than 50 SNPs were not assessed, because in short-read data SNP-poor windows mark poorly mappable or conserved sequence: the share of windows that contain a bubble rises from 0% in the SNP-poorest quintile of windows to 78% in the SNP-richest, and taking the lowest-*π* windows as sweep candidates therefore produces an apparent absence of bubbles (0.1% versus 46% of windows) that disappears as the SNP floor is raised. Sweep-like windows were defined as the lowest 5% of *D* among the assessed windows and high-*D* windows as the highest 5%; *π* is reported but was not used as a criterion. The scan was repeated with 100-kb and 1-Mb windows (floor of 500 and 5,000 SNPs). To separate the high-*D* tail from population structure, the 277 lines were grouped by principal component analysis of 26,643 thinned chromosome-1 SNPs (minor allele frequency *≥* 0.05, every 150th site) and K-means with three clusters on the first two components, which separate the tropical lines (89, the cluster containing CML103) from the B73-related stiff-stalk lines and the other temperate lines (188 together); allele counts were recomputed within the 188 temperate lines and the 10-kb scan repeated. The recombination rate of each window was interpolated from the NAM genetic map (7,386 GBS markers at 0.2-cM resolution; McMullen et al. 2009; Ogut et al. 2015) after lifting the marker positions from AGPv2 to NAM5 (6,660 markers), and windows whose midpoint lies within 20% of the arm length from the centromere, estimated as the median position of the CentC repeats of the MaizeGDB annotation, were flagged as pericentromeric.

Each bubble of the graph carries its complexity score and class (Section 3.4) and whether it overlaps a TE of the MaizeGDB annotation (bedtools intersect; Quinlan 2014). Per window, the number of bubbles, the mean complexity per bubble, the fraction of high-complexity bubbles, the fraction of TE-overlapping bubbles (bubbles whose reference interval shares at least one base pair with a record of the MaizeGDB TE annotation, whether the bubble contains the record or lies within it) and the median longest path were summarised. Sweep-like and background windows were compared with Fisher’s exact test (presence of a bubble) and two-sided Mann–Whitney *U* tests, within quartiles of SNP count and of recombination rate and separately for pericentromeric and chromosome-arm windows. TE superfamilies were counted over all TE overlaps of the bubbles of each window class. Genes overlapping sweep-like windows were tested for GO enrichment against the genes of the background windows (one-sided Fisher’s exact test per term with at least five genes, Benjamini–Hochberg correction, *q ≤* 0.05). Independently of the windows, every SNP was assigned to the interval of the complexity partition it falls in (high-, medium- or low-complexity bubble or conserved interval), and *π* per bp and Tajima’s *D* were computed from the pooled allele counts of each class, with 95% intervals from 200 block-bootstrap replicates over the 20 chromosome arms.

To compare the empirical thresholds with neutral demography, 277 haploid genomes were simulated with msprime 1.4 (Kelleher et al. 2016; Baumdicker et al. 2022) in 1-Mb segments cut into 10-kb windows, and Tajima’s *D* was computed as in the scan (floor of 50 SNPs; 100 replicates per model). The models were a constant population of 123,000; the domestication history of Beissinger et al. (2016), with an ancestral size of 123,000, a bottleneck to 5% 9,000 generations ago and exponential growth to 370,000; bottlenecks to 2% and 10%; a bottleneck held for 1,000 generations; and a split into a temperate and a tropical deme 4,000 generations ago with symmetric migration 10*^−^*^4^ or 8,000 generations ago with 10*^−^*^5^, sampling 188 and 89 genomes as in the panel. The mutation rate was 3 *×*10*^−^*^8^ per bp and generation (Clark et al. 2005) and the recombination rate 5 *×* 10*^−^*^9^ (0.5 cM/Mb), with 10*^−^*^9^ and 2 *×* 10*^−^*^8^ as alternatives, and in two models the simulated SNPs were thinned to the density of the HapMap calls (241 per window). The share of simulated windows beyond the empirical thresholds is reported rather than window-wise *p* values, because no model reproduces the width of the empirical distribution.

To see how hard and soft sweeps influence the two statistics, completed sweeps were simulated in a single population with the SweepGenicSelection model of msprime at the centre of a 400-kb segment (100 replicates per scenario; population size rescaled to *N* = 10,000 with *s* = 0.05, mutation rate 3*×*10*^−^*^7^ and recombination rate 5*×*10*^−^*^8^ per bp, equivalent to *N* = 100,000, *s* = 0.005, 3 *×* 10*^−^*^8^ and 5 *×* 10*^−^*^9^): a hard sweep from a single copy, completed at sampling or 2,000 generations earlier; soft sweeps from standing variation at a frequency of 5% (completed at sampling or 2,000 generations earlier) or 20% (at sampling); and a neutral control. From each genealogy, *D* of the SNPs among 277 genomes was computed per 10-kb window as in the scan, and the number of distinct haplotypes among 58 other genomes was counted per window after placing a second, infinite-sites mutation process on the same genealogy at 0.1, 1.2 or 12 expected mutations per window and 4*N* generations; each distinct haplotype stands for a walk through a bubble of a 58-assembly graph.

The sensitivity of the scan to paralog-like sites and to residual heterozygosity was tested with the per-site fields of the HapMap 3.2.1 VCFs: the number of lines called (NZ), the number of heterozygous calls (HT) and the Panzea DUP flag, which marks sites with a heterozygote frequency above 3% among the 916 taxa of HapMap 3.1.1 and is therefore independent of the 277 lines. These fields were summarised per complexity class over the SNPs of each class (Supplementary Table S18), and the pooled *D* was recomputed after removing DUP-flagged sites, sites called in fewer than 260 lines and sites with heterozygous calls in more than 3% or 1% of the lines (Figure 5b). Per window, the mean heterozygote rate, the share of DUP-flagged SNPs and their Spearman correlations with *π* and *D* were computed. The 10-kb scan was then repeated with the same procedure on three site sets, without the DUP-flagged sites, without the DUP-flagged sites and the sites with more than 3% heterozygous lines, and, as a control, without as many sites chosen at random as the DUP filter removes, each with its own empirical 5% thresholds, and the bubble comparison was repeated on the resulting labels.

The frequency spectrum of the graph was obtained from the merged SV calls of the 58 genomes (one record per bubble; Section 3.3): for every bubble, the genomes with a call, the distinct walks observed among them (the realised number of alleles, as opposed to the number of paths the topology permits) and the genomes whose walk is not the reference path were counted, and the frequency of the minor walk (the rarer of the reference and the non-reference walks among the called genomes) and whether the non-reference walk is a singleton were derived. Bubbles were assigned to the 10-kb window of the scan that contains their start, and the walk counts of the bubbles in sweep-like and high-*D* windows were compared with those in background windows by two-sided Mann–Whitney *U* tests.

### 3.6 Population structure

Principal component analysis was computed on the SV genotype matrix of the 58-genome panel (one row per genome, one column per SV, genotype coded 0/1, missing calls imputed with the matrix mean; scikit-learn), and the genomes were grouped by K-means on the first two components, with *K* chosen by the elbow method as above. For ADMIXTURE (Alexander et al. 2009) the VCF was restricted to the ten chromosomes and converted with PLINK 2 (Chang et al. 2015, --max-alleles 2); ADMIXTURE was run with a fixed seed for *K* = 2 to 9 with ten-fold cross-validation. The cross-validation error is lowest at *K* = 2 and increases monotonically, so it offers no optimum beyond the first split of the panel; *K* = 3, the number of groups identified by the PCA, is presented and all runs are provided with the code.

### 3.7 Functional Annotation

All annotations use *Zm-B73-REFERENCE-NAM-5.0* coordinates. Genes and pseudogenes were taken from the NCBI RefSeq annotation of GCF_902167145.1 (https://ftp.ncbi.nlm.nih.gov/genomes/all/GCF/902/167/145/GCF_902167145.1_Zm-B73-REFERENCE-NAM-5.0/) together with its Gene Ontology annotation file, and transposable elements from the MaizeGDB TE annotation of the same assembly (https://download.maizegdb.org/Zm-B73-REFERENCE-NAM-5.0/Zm-B73-REFERENCE-NAM-5.0.TE.gff3.gz). NCBI gene identifiers were translated to Zm00001eb gene models with the MaizeGDB cross-reference table; GO terms of the genes in sweep-like windows were taken from the NCBI annotation and the MaizeGDB UniProt GO table, with term names from go-basic.obo. Complexity classes and selection-scan windows were intersected with these annotations using bedtools intersect -loj (v2.30.0; Quinlan 2014), and the composition of each class was summarised as the proportion of overlaps falling on genes, pseudogenes, TEs (by superfamily) and unannotated sequence. The counts of gene, pseudogene, TE and unannotated overlaps were compared between the four classes with a *χ*^2^ test of independence. GO enrichment of the genes found only in high-complexity bubbles and of the genes found only in highly conserved intervals was computed per GO term with a one-sided Fisher’s exact test on the annotation counts (annotations of the term among the annotations of the gene set versus among all annotations of the NCBI GO table), with Benjamini–Hochberg correction and *q ≤* 0.05 as the threshold.

### 3.8 Gene Expression

Both Expression Atlas tables report TPM per Zm00001eb gene model, to which NCBI genes were translated with the MaizeGDB cross-reference table. Expression breadth (number of tissues with TPM *≥* 1) and level (maximum TPM) in the B73 atlas were compared between the gene sets of the complexity classes (genes overlapping only one class, or all four; Section 3.7) with two-sided Mann–Whitney *U* tests against the conserved-only set. For the SV–expression comparison, genes were intersected with the bubbles (bedtools intersect), and for every gene–bubble pair the NAM founders carrying the reference path of the bubble were compared with the founders carrying any other path, in each tissue with at least three founders per group, by a two-sided Mann–Whitney *U* test on log_2_(TPM + 1); pairs needed at least four founders per group. The smallest tissue *p* value of a pair was Bonferroni-corrected for the number of tissues tested and the pair *p* values were Benjamini–Hochberg corrected over all pairs (*q ≤* 0.05). These are associations between a structural genotype and expression in 25 related inbreds; they are not corrected for population structure or linked variation and are not claims of causality.

## 4 Discussion

This study set out to map the structural variation of maize as the bubbles of a 58-genome pangenome graph, to score and classify the complexity of every bubble, to describe the TE and gene content of the classes and the population structure in the SV genotypes, to test with an independent SNP panel whether the complex regions are the targets of recent hard sweeps, and to relate the structural context of genes to their expression. TEs generate the structural complexity of the graph: 96% of the annotation overlaps in high-complexity bubbles are TEs, and the genes confined to these bubbles are enriched for transposase, chromatin, defence and stress functions. The SV genotypes recover the heterotic groups of maize breeding. Windows with a sweep-like frequency spectrum hold as many bubbles as the rest but simpler ones, and windows with an excess of intermediate-frequency alleles hold the most complex ones, so structural complexity is standing variation that hard sweeps reduce and maintained polymorphism preserves, not a target of selection. Genes confined to complex bubbles are expressed in fewer tissues and at lower levels, and for one gene in eight that overlaps a bubble the expression of a NAM founder tracks its walk through the bubble.

### 4.1 Using k-mer-based phylogenomics for reconstructing maize breeding histories

Alignment-free comparison by *k*-mers (Jenike et al. 2025; Van Etten et al. 2023; Forsdyke 2019) avoids, in a genome as repetitive as that of maize (Schnable et al. 2009), the reference bias of alignment-based comparisons. The clustering of the 58-genome panel by the pairwise Jaccard similarity of MinHash sketches (Figure 1) recovered the stiff stalk, Lancaster and non-stiff-stalk, tropical and Northern and European Flint groups that define maize breeding (Hufford et al. 2012; Yang et al. 2017; Mir et al. 2013): Mo17 grouped with its US Lancaster relatives, the European Flints with the Northern Flint sweet corns of the NAM panel. The method also resolved fine-scale distinctions such as the divergence between B73 and B104 despite their shared Iowa Stiff Stalk Synthetic (BSSS) ancestry (Manchanda 2022).

PCA and ADMIXTURE on the SV genotypes (Figure 2) agree with the alignment-free tree. The dominant axis of SV variation separates temperate from tropical germplasm, as it does for SNP data in maize diversity panels (Hufford et al. 2012; Yang et al. 2017), and the NAM founders classified as of mixed tropical and temperate background (McMullen et al. 2009) appear as admixed. The third ADMIXTURE ancestry separates the stiff stalk and Lancaster lines from a group around Oh43 and W22 that also contains the Chinese lines huangzaosi, Chang7-2, Jing92 and Dan340 and the European Flints EP1 and F7. The Flint ancestry of European maize is well documented (Mir et al. 2013); the affinity of these Chinese lines with Oh43 and W22 has not been described and deserves a dedicated analysis. Because the panel is dominated by North American and Chinese breeding lines and holds only four African and four European genomes, this structure is not read here as a record of continental adaptation (Liu et al. 2020a; Dominguez et al. 2024); what the SV genotypes recover is the structure of breeding germplasm. The chromosome-wise comparison adds that this structure is a genome-wide average: among the temperate lines the nearest relative of a genome changes from chromosome to chromosome, as expected for lines derived from one another by backcrossing and selection, and a single introgressed chromosome, such as the *mexicana* segment of TPD BC8S3, is visible against its W22 background. For reading pedigree relatedness from assemblies, the chromosome rather than the genome is therefore the unit of comparison.

### 4.2 Structural Variants and Genome Complexity

To describe the physical nature of these genomic differentiation, the complexity score *C* was computed for every bubble of the pangenome graph (Method 3.4). That TEs generate most of the structural variation of maize is not new: it was the conclusion of the first comparisons of allelic haplotypes between inbred lines (Fu and Dooner 2002; Brunner et al. 2005; Morgante et al. 2005), the basis of the plant pangenome concept (Morgante et al. 2007) and the result of the genome-wide surveys and assemblies that followed (Springer et al. 2009; Anderson et al. 2019; Hufford et al. 2021; Stitzer et al. 2021). What the graph adds is a quantification locus by locus on 58 genomes: the structural variation of the panel falls into classes that differ in kind and not only in amount, with TEs making up 96% of the overlaps of the most complex class, and it is this classification that makes the comparisons with the frequency spectrum and with expression possible. The genes confined to high-complexity bubbles carry the signature of this origin: they are enriched for transposase, DNA-recombination and chromatin functions, the hallmarks of TE-derived gene models and of tandemly duplicated families, and for defence and stress functions, whereas the genes confined to conserved intervals are the transcription factors, ribosomal proteins and cell-wall genes of the single-copy core.

### 4.3 Structural complexity follows the frequency spectrum: hard sweeps simplify, intermediate-frequency variation is complex

Are the structurally most complex regions of the pangenome the targets of recent hard selective sweeps? The question arises because the complex bubbles concentrate the TE-derived and defence-related variation on which selection could act, and because an association between complexity and selection would make the complexity classes informative for breeding. With a frequency-spectrum scan that is independent of the graph, the answer is no. Windows with the excess of rare SNP alleles that follows a selective sweep contain bubbles as often as other windows, but their bubbles are simpler: fewer multi-path, high-complexity bubbles and more low-complexity ones, a difference that is robust to window size, SNP density, recombination rate, chromosomal position and the removal of the tropical lines (Figure 6). This is what a sweep is expected to do to a graph built from assemblies: it removes haplotype diversity, and the number of possible paths through a bubble grows with the number of distinct structural haplotypes the panel retains at that locus. Coalescent simulations of completed sweeps define the kind of sweep meant here: a hard sweep drives *D* of the surrounding SNPs to *−*2 and removes two thirds of the distinct walks that a 58-genome graph realises at the locus, whereas a soft sweep from an allele already common when selection begins leaves both nearly unchanged, so the sweep-like tail and the simplification of the graph are, within the limits of the simulated scenarios, what hard sweeps leave and soft sweeps do not. The frequency spectrum of the graph itself shows the same pattern from the other side: in the sweep-like windows of the independent panel, the walks of the 58 assemblies show the excess of rare SV alleles and the loss of walks that the SNPs show, and in the high-*D* windows the excess of intermediate-frequency walks. The two data sets record the same genealogies; the SNP panel serves as the instrument because the frequency spectrum of biallelic SNPs in 277 lines has a null distribution, whereas that of multi-allelic bubbles called from 58 genomes has none. The opposite tail is consistent with the reading: windows with an excess of intermediate-frequency alleles hold the most complex bubbles, and the SNPs inside high-complexity bubbles have a positive Tajima’s *D* while those inside low-complexity bubbles have a negative one. Such an excess is produced by balancing selection, by population structure and by old polymorphism alike, and part of it here by collapsed paralogs (below); these data do not separate them, and balancing selection at particular loci is not claimed. What remains in sweep-like regions is dominated by large TE presence–absence variants, in particular Gypsy and Copia LTR retrotransposons, whereas the TIR transposons and Helitrons that are enriched near genes (Feschotte et al. 2002; Chuong et al. 2017) are depleted, consistent with the gene-poor, low-recombination and often pericentromeric location of these windows (SanMiguel et al. 1998; Baucom et al. 2009; Langmüller et al. 2023); high-*D* windows, by contrast, carry a TE spectrum close to the genome average. The TE-driven complexity described above therefore behaves as standing structural variation: hard sweeps reduce it, long-maintained polymorphism, whatever maintains it, preserves it, and there is no sign that it is itself a product of positive selection. This is a statement about the genealogy, not about the mutation process: TE insertion rates set how many walks a bubble accumulates, but a sweep removes the same proportion of them whatever the rate, and the comparison of windows within one panel holds the mutation process constant.

Five limitations apply to this comparison. First, the 282 panel is not the panel of assemblies (34 lines are shared), so the scan describes selection in maize breeding germplasm in general rather than in the 58 genomes. Second, negative Tajima’s *D* also arises from demographic expansion and from linked selection in regions of low recombination, and positive *D* from population structure. The enrichment of sweep-like windows near centromeres points to linked selection. This is why the terms sweep-like and high-*D* windows are used rather than sweeps and balancing selection, and why the comparison was repeated within recombination-rate quartiles, within chromosome arms and within the temperate lines alone, where 70% of both tails are recovered. Third, the scan is restricted to the 64% of 10-kb windows with at least 50 SNPs; in the SNP-poorest windows, which hold no bubbles and in which *D* could not be assessed, the question cannot be addressed with short-read data. Fourth, the thresholds of the scan are empirical. Coalescent simulations of the published demography of maize and of several alternatives place both tails far outside the neutral range (fewer than 2% of neutral windows reach either threshold). No neutral model, however, reproduces the width of the empirical distribution, which reflects a pedigree-related breeding panel under pervasive linked selection. The simulations therefore yield no *p* value for an individual window, and no conclusion is drawn about any single window. Fifth, the SNPs of the 282 panel are short-read calls against one reference. They come from the whole-genome sequencing of HapMap 3 (Bukowski et al. 2018), not from a genotyping array, so the frequency spectrum is not shaped by the ascertainment of array markers, although the uneven sequencing depth of HapMap 3 can bias the calling of rare alleles. A tenth of the sites behave like collapsed paralogs (Figure 5a). These sites inflate *D* and account for part of the high-*D* tail and for its apparent excess of TE-overlapping, long-path bubbles, which are therefore not interpreted. The sweep-like tail is nearly free of them, and the bubble contrast is the same with and without them. The graph side of the comparison is not exposed to read mapping, because the bubbles are called from whole-genome alignments of assemblies, but an assembly collapses residual heterozygosity into one haplotype or a gap; missing walk calls are not enriched in the complex bubbles.

### 4.4 Structural variation and gene expression

That the structural context of a gene shows in its expression is expected from three lines of evidence. TE insertions near genes reduce their expression through the silencing that targets the element, in Arabidopsis (Hollister and Gaut 2009; Wang et al. 2013) as in maize, where some TE families instead supply stress-responsive enhancers (Makarevitch et al. 2015). Genes of the dispensable maize genome are expressed in subsets of lines only (Hirsch et al. 2014) and, in the NAM founders, at lower levels and in fewer tissues than core genes (Hufford et al. 2021). And structural variants account for a large share of the expression differences between accessions in tomato and rapeseed (Alonge et al. 2020; Zhang et al. 2024), while in maize rare alleles are associated with the dysregulation of expression (Kremling et al. 2018). The present results place these observations on the graph. Genes confined to high-complexity bubbles are expressed in fewer tissues and at lower levels than genes in conserved intervals, and fewer of them have a MaizeGDB gene model, as expected for genes embedded in TE-rich, structurally volatile sequence (Hollister and Gaut 2009; Stitzer et al. 2021). Within the NAM founders, one gene in eight that overlaps a bubble shows expression that tracks the walk of the founder through that bubble, most often with lower expression on the non-reference path. This is consistent with disruption or partial absence of the gene on the alternative SV allele, the pattern reported for SV-associated expression differences in tomato (Alonge et al. 2020), but also with the mapping bias of read-based quantification towards the B73 reference: reads from a founder whose copy of the gene diverges from B73 map less well, which lowers its apparent expression (Degner et al. 2009). Two observations argue against a pure artefact without excluding it. The rate of association does not depend on the complexity class of the bubble, so a simple presence–absence variant affects expression as often as a multi-path bubble, where mapping should be hardest, and the direction is not uniform, a quarter of the associations showing higher expression on the non-reference walk. Separating the two requires quantifying expression against the graph, which haplotype-aware pantranscriptome methods now allow (Sibbesen et al. 2023), or against each founder’s own assembly; this has not been done here. With 25 founders that fall into tropical and temperate groups, the associations are confounded with ancestry and linkage, and they are presented as candidates rather than as causal effects.

## 5 Implications for Breeding and Future Research

The complexity classes provide an annotation layer for SV-informed breeding: high-complexity bubbles mark the loci at which the panel holds many structural haplotypes, most of them TE-derived, and low-complexity bubbles the loci at which one alternative SV allele segregates. The result that sweep-like regions retain mainly large TE presence–absence variants suggests that such variants are the structural markers most likely to tag selected haplotypes. Three uses follow for marker-based selection, association mapping and genomic prediction. First, markers: SNPs called by short-read mapping against B73 are less reliable inside complex bubbles, where calls are missing in more lines and paralog-like sites are 1.4 times more frequent (Figure 5a), and they are absent where the haplotype of interest has no counterpart in the reference. The complexity classes tell at which loci a marker should be a SV allele, genotyped from a haplotype graph (Bradbury et al. 2022) or from the pangenome graph, rather than a SNP. Second, association mapping: in tomato, adding structural variants from a graph pangenome to the marker set raised the heritability captured by GWAS by a quarter, mostly by resolving incomplete linkage disequilibrium between SNPs and causal structural variants (Zhou et al. 2022). The 287,854 bubbles of the graph, genotyped in 58 lines, are such markers for maize, and the 34 lines shared with the 282 panel could serve to impute their walks into it. Third, genomic prediction: the gain from adding SV alleles to SNP-based prediction (Meuwissen et al. 2001) is expected where causal variants are poorly tagged by SNPs, which by the results above is in the high-complexity bubbles that hold the defence and stress genes and in the high-*D* regions. Prediction models that weight markers by genomic context (Ramstein et al. 2019) can use the classes as such a weight. Reviews of crop pangenomes note that a complete path from a structural variant to a released variety, that is, a variant identified in a pangenome, turned into a marker or an edited allele and carried through selection into a new cultivar, has yet to be demonstrated (Schreiber et al. 2024); the annotation proposed here is a step on the marker side of that path. The pipeline is reproducible from public data and can be rerun as further chromosome-level assemblies become available. SNP calls from the assemblies themselves, rather than from a separate read-mapping panel, would remove the first and third limitation above. A demographic model fitted to the assembled lines themselves, rather than the published model of the mapping panel used here as a baseline, would allow the frequency spectrum of the walks to be tested formally.

## 6 Conclusion

A pangenome graph is usually presented as a better reference. It has been used here as a measurement: the number of structural haplotypes that a panel of assemblies retains at a locus, read from the topology of its bubbles, is a quantity about which population-genetic theory makes predictions, and in maize it behaves as the theory predicts for standing variation, high where the frequency spectrum of an independent panel indicates maintained polymorphism and low where it indicates a hard sweep. Two consequences follow. For the biology of the maize genome, the TE-generated structural complexity that covers most of the reference is not a product of recent positive selection but the material on which selection acts, and the genes it holds are enriched for defence, stress and chromatin functions. For the use of pangenomes in breeding, the complexity classes say at which loci a SNP marker suffices and at which the SV allele must be genotyped, and the walk of a genome through a bubble is, for one gene in eight, a marker of the expression state of that gene. What is still missing is a null model for the frequency spectrum of the graph itself, which needs a demographic model fitted to the assembled lines and a mutation model for TE insertions, and an assembly-based quantification of expression; both come within reach as chromosome-level assemblies accumulate, and the pipeline presented here is built to be rerun on them.

## Acknowledgements

The authors acknowledge the use of the Panzea, NCBI, MaizeGDB, Ensembl Plants and Expression Atlas resources. AH also thanks the University of Hohenheim for supporting the publication of this work.

## Availability of data and materials

The datasets generated and/or analysed during the current study are available in the following repositories:

- The genome assemblies of the 58-genome panel were retrieved from the NCBI genome database (https://www.ncbi.nlm.nih.gov/datasets/genome/?taxon=381124).
- Gene expression data were obtained from the Expression Atlas (https://www.ebi.ac.uk/gxa), accessions E-GEOD-50191 and E-MTAB-8633.
- The HapMap 3.2.1 genotypes of the Maize 282 association panel and the NAM 0.2-cM genetic map were obtained from Panzea (https://www.panzea.org), the former as the folder 282_onHmp321 of the HapMap 3 data set of the CyVerse Data Commons (Q. Sun, Cornell University, 2018; DOI 10.7946/P28H0C; Open Data Commons PDDL); the assembly chain files from Ensembl Plants (https://ftp.ensemblgenomes.ebi.ac.uk/pub/plants/current/assembly_chain/zea_mays/).
- The structural variant calls of the 58-genome panel (bgzip-compressed, tabix-indexed VCF) and the allele counts of the 282 panel used by the frequency-spectrum scan are deposited at Zenodo ([Zenodo DOI to be inserted]).
- The pangenome graph of the 58-genome panel (GFA, 9.5 GB) and the bubble table can be regenerated from the public assemblies with the pipeline and are available from the corresponding author on reasonable request.

## Abbreviations

BUSCO: Benchmarking Universal Single-Copy Orthologs
GO: Gene Ontology
LTR: Long Terminal Repeat
NAM: Nested Association Mapping
NCBI: National Center for Biotechnology Information
PCA: Principal Component Analysis
SNP: Single Nucleotide Polymorphism
SV: Structural Variant
TE: Transposable Element
TIR: Terminal Inverted Repeat
TPM: Transcripts Per Million

## Ethics approval and consent to participate

Not applicable. This study used publicly available genome assemblies and genotype data sets.

## Consent for publication

Not applicable.

## Authors’ contributions

AH conceived the study, built the pangenome graph, performed the transposable element, frequency-spectrum and expression analyses and wrote the manuscript. KS supervised the study, contributed to its design and to the interpretation of the results, and revised the manuscript. Both authors read and approved the final manuscript.

## Supplementary information

Supplementary Figures S1–S7 and Supplementary Tables S1–S15 are provided as a separate file (Supplementary Material); the tables are also provided as separate files, and Tables S5, S6 and S9 are provided as files only.

- Supplementary Table S1: the 58-genome panel with NCBI accession, cultivar, country and continent of origin and sequencing project.
- Supplementary Table S2: QUAST and BUSCO assembly quality metrics of the 58-genome panel.
- Supplementary Table S3: TE superfamilies by complexity class (%).
- Supplementary Table S4: GO terms enriched among the genes found only in high-complexity bubbles and among the genes found only in highly conserved intervals.
- Supplementary Table S5 (file): the 6,791 sweep-like 10-kb windows with SNP count, *π*, Tajima’s *D*, recombination rate, centromere distance and bubble statistics (Zm-B73-REFERENCE-NAM-5.0 coordinates).
- Supplementary Table S6 (file): the 1,092 genes overlapping sweep-like windows with NCBI gene identifier, description, coordinates and Gene Ontology terms.
- Supplementary Table S7: GO terms enriched among the genes of the sweep-like windows.
- Supplementary Table S8: sensitivity of the comparison between the two tails of the scan and the background windows to the window size.
- Supplementary Table S9 (file): the 2,612 gene–bubble pairs with an expression difference between the reference and the alternative path in the NAM founders (*q ≤* 0.05).
- Supplementary Table S10: nucleotide diversity and Tajima’s *D* of the 282-panel SNPs inside bubbles of each complexity class and inside conserved intervals.
- Supplementary Table S11: the comparison of Table S8 repeated with the scan restricted to the temperate lines of the 282 panel.
- Supplementary Table S12: Tajima’s *D* per 10-kb window in coalescent simulations of 277 genomes under neutral demographic models, compared with the 282 panel.
- Supplementary Table S13: coalescent simulations of hard and soft sweeps: Tajima’s *D* of the SNPs among 277 genomes and distinct haplotypes among 58 genomes near the selected site.
- Supplementary Table S14: the scan repeated without DUP-flagged and heterozygous sites, and the bubble comparison on the resulting labels.
- Supplementary Table S15: genome *×* chromosome combinations that deviate from the genome-wide relatedness by at least two standard deviations, with the nearest genome genome-wide and on the chromosome.

## References

Alexander DH, Novembre J, Lange K (2009) Fast model-based estimation of ancestry in unrelated individuals. Genome research 19(9):1655–1664

Alkan C, Coe BP, Eichler EE (2011) Genome structural variation discovery and genotyping. Nature reviews genetics 12(5):363–376

Alonge M, Wang X, Benoit M, et al (2020) Major impacts of widespread structural variation on gene expression and crop improvement in tomato. Cell 182(1):145–161

Anderson SN, Stitzer MC, Brohammer AB, et al (2019) Transposable elements contribute to dynamic genome content in maize. The Plant Journal 100(5):1052–1065

Baucom RS, Estill JC, Chaparro C, et al (2009) Exceptional diversity, non-random distribution, and rapid evolution of retroelements in the b73 maize genome. PLoS genetics 5(11):e1000732

Baumdicker F, Bisschop G, Goldstein D, et al (2022) Efficient ancestry and mutation simulation with msprime 1.0. Genetics 220(3):iyab229

Beissinger TM, Wang L, Crosby K, et al (2016) Recent demography drives changes in linked selection across the maize genome. Nature Plants 2:16084

Berube B, Ernst E, Cahn J, et al (2024) Teosinte pollen drive guides maize diversification and domestication by RNAi. Nature 633(8029):380–388

Bomblies K, Lempe J, Epple P, et al (2007) Autoimmune response as a mechanism for a Dobzhansky-Muller-type incompatibility syndrome in plants. PLoS Biology 5(9):e236

Bornowski N, Michel KJ, Hamilton JP, et al (2021) Genomic variation within the maize stiff-stalk heterotic germplasm pool. The Plant Genome 14(3):e20114. 10.1002/tpg2.20114

Bradbury PJ, Casstevens T, Jensen SE, et al (2022) The Practical Haplotype Graph, a platform for storing and using pangenomes for imputation. Bioinformatics 38(15):3698–3702

Brunner S, Fengler K, Morgante M, et al (2005) Evolution of DNA sequence nonhomologies among maize inbreds. The Plant Cell 17(2):343–360

Bukowski R, Guo X, Lu Y, et al (2018) Construction of the third-generation Zea mays haplotype map. GigaScience 7(1):gix134

Chae E, Bomblies K, Kim ST, et al (2014) Species-wide genetic incompatibility analysis identifies immune genes as hot spots of deleterious epistasis. Cell 159(6):1341–1351

Chang CC, Chow CC, Tellier LC, et al (2015) Second-generation plink: rising to the challenge of larger and richer datasets. Gigascience 4(1):7

Chen J, Wang Z, Tan K, et al (2023) A complete telomere-to-telomere assembly of the maize genome. Nature Genetics 55(7):1221–1231

Chikhi R, Medvedev P (2014) Informed and automated k-mer size selection for genome assembly. Bioinformatics 30(1):31–37

Chuong EB, Elde NC, Feschotte C (2017) Regulatory activities of transposable elements: from conflicts to benefits. Nature Reviews Genetics 18(2):71–86

Clark RM, Tavaré S, Doebley J (2005) Estimating a nucleotide substitution rate for maize from polymorphism at a major domestication locus. Molecular Biology and Evolution 22(11):2304–2312

Degner JF, Marioni JC, Pai AA, et al (2009) Effect of read-mapping biases on detecting allele-specific expression from RNA-sequencing data. Bioinformatics 25(24):3207–3212

Della Coletta R, Qiu Y, Ou S, et al (2021) How the pan-genome is changing crop genomics and improvement. Genome biology 22:1–19

Dominguez PG, Freilij D, Lia VV (2024) A genomic journey across the past, present, and future of south american maize. Journal of Experimental Botany 75(22):7006–7018

Eizenga JM, Novak AM, Sibbesen JA, et al (2020) Pangenome graphs. Annual review of genomics and human genetics 21(1):139–162

Feschotte C, Jiang N, Wessler S (2002) Plant transposable elements: where genetics meets genomics. Nature Reviews Genetics 3(5):329–341

Flint-Garcia SA, Thuillet AC, Yu J, et al (2005) Maize association population: a high-resolution platform for quantitative trait locus dissection. The Plant Journal 44(6):1054–1064

Forsdyke DR (2019) Success of alignment-free oligonucleotide (k-mer) analysis confirms relative importance of genomes not genes in speciation and phylogeny. Biological Journal of the Linnean Society 128(2):239–250

Fu H, Dooner HK (2002) Intraspecific violation of genetic colinearity and its implications in maize. Proceedings of the National Academy of Sciences 99(14):9573–9578

Gabur I, Chawla HS, Snowdon RJ, et al (2019) Connecting genome structural variation with complex traits in crop plants. Theoretical and applied genetics 132:733–750

Gage JL, Vaillancourt B, Hamilton JP, et al (2019) Multiple maize reference genomes impact the identification of variants by genome-wide association study in a diverse inbred panel. The Plant Genome 12(2):180069

Garrison E, Sirén J, Novak AM, et al (2018) Variation graph toolkit improves read mapping by representing genetic variation in the reference. Nature Biotechnology 36(9):875–879

Göktay M, Fulgione A, Hancock AM (2021) A new catalog of structural variants in 1,301 A. thaliana lines from Africa, Eurasia, and North America reveals a signature of balancing selection at defense response genes. Molecular Biology and Evolution 38(4):1498–1511

Golicz AA, Bayer PE, Barker GC, et al (2016) The pangenome of an agronomically important crop plant brassica oleracea. Nature communications 7(1):13390

Gui S, Wei W, Jiang C, et al (2022) A pan-Zea genome map for enhancing maize improvement. Genome Biology 23:178

Haberer G, Kamal N, Bauer E, et al (2020) European maize genomes highlight intraspecies variation in repeat and gene content. Nature Genetics 52(9):950–957. 10.1038/s41588-020-0671-9

Hämälä T, Wafula EK, Guiltinan MJ, et al (2021) Genomic structural variants constrain and facilitate adaptation in natural populations of Theobroma cacao, the chocolate tree. Proceedings of the National Academy of Sciences 118(35):e2102914118

Hickey G, Monlong J, Ebler J, et al (2024) Pangenome graph construction from genome alignments with Minigraph-Cactus. Nature Biotechnology 42(4):663–673

Hirsch CN, Foerster JM, Johnson JM, et al (2014) Insights into the maize pan-genome and pan-transcriptome. The Plant Cell 26(1):121–135

Hirsch CN, Hirsch CD, Brohammer AB, et al (2016) Draft assembly of elite inbred line PH207 provides insights into genomic and transcriptome diversity in maize. The Plant Cell 28(11):2700–2714. 10.1105/tpc.16.00353

Hollister JD, Gaut BS (2009) Epigenetic silencing of transposable elements: a trade-off between reduced transposition and deleterious effects on neighboring gene expression. Genome Research 19(8):1419–1428

Hufford MB, Xu X, Van Heerwaarden J, et al (2012) Comparative population genomics of maize domestication and improvement. Nature genetics 44(7):808–811

Hufford MB, Seetharam AS, Woodhouse MR, et al (2021) De novo assembly, annotation, and comparative analysis of 26 diverse maize genomes. Science 373(6555):655–662

Irber L, Pierce-Ward NT, Abuelanin M, et al (2024) sourmash v4: A multitool to quickly search, compare, and analyze genomic and metagenomic data sets. Journal of Open Source Software 9(98):6830

Jayakodi M, Lu Q, Pidon H, et al (2024) Structural variation in the pangenome of wild and domesticated barley. Nature 636(8043):654–662

Jenike KM, Campos-Domínguez L, Boddé M, et al (2025) k-mer approaches for biodiversity genomics. Genome research 35(2):219–230

Jiao WB, Schneeberger K (2020) Chromosome-level assemblies of multiple Arabidopsis genomes reveal hotspots of rearrangements with altered evolutionary dynamics. Nature Communications 11:989

Jiao Y, Peluso P, Shi J, et al (2017) Improved maize reference genome with single-molecule technologies. Nature 546(7659):524–527

Jin S, Han Z, Hu Y, et al (2023) Structural variation (sv)-based pan-genome and gwas reveal the impacts of svs on the speciation and diversification of allotetraploid cottons. Molecular Plant 16(4):678–693

Kelleher J, Etheridge AM, McVean G (2016) Efficient coalescent simulation and genealogical analysis for large sample sizes. PLoS Computational Biology 12(5):e1004842

Kou Y, Liao Y, Toivainen T, et al (2020) Evolutionary genomics of structural variation in Asian rice (Oryza sativa) domestication. Molecular Biology and Evolution 37(12):3507–3524

Kremling KA, Chen SY, Su MH, et al (2018) Dysregulation of expression correlates with rare-allele burden and fitness loss in maize. Nature 555(7697):520–523

Langmüller AM, Nolte V, Dolezal M, et al (2023) The genomic distribution of transposable elements is driven by spatially variable purifying selection. Nucleic Acids Research 51(17):9203–9213

Li H, Feng X, Chu C (2020) The design and construction of reference pangenome graphs with minigraph. Genome biology 21:1–19

Lian Q, Huettel B, Walkemeier B, et al (2024) A pan-genome of 69 Arabidopsis thaliana accessions reveals a conserved genome structure throughout the global species range. Nature Genetics 56(5):982–991

Liao WW, Asri M, Ebler J, et al (2023) A draft human pangenome reference. Nature 617(7960):312–324

Lin G, He C, Zheng J, et al (2021) Chromosome-level genome assembly of a regenerable maize inbred line a188. Genome Biology 22:175. 10.1186/s13059-021-02396-x

Liu J, Fernie AR, Yan J (2020a) The past, present, and future of maize improvement: domestication, genomics, and functional genomic routes toward crop enhancement. Plant Communications 1(1)

Liu Y, Du H, Li P, et al (2020b) Pan-genome of wild and cultivated soybeans. Cell 182(1):162–176

Makarevitch I, Waters AJ, West PT, et al (2015) Transposable elements contribute to activation of maize genes in response to abiotic stress. PLoS Genetics 11(1):e1004915

Manchanda N (2022) Characterization of assemblies and annotations and comparative genomics of maize inbred lines b73 and b104. PhD thesis, Iowa State University

Maynard Smith J, Haigh J (1974) The hitch-hiking effect of a favourable gene. Genetical Research 23(1):23–35

McMullen MD, Kresovich S, Villeda HS, et al (2009) Genetic properties of the maize nested association mapping population. Science 325(5941):737–740

Mérot C, Oomen RA, Tigano A, et al (2020) A roadmap for understanding the evolutionary significance of structural genomic variation. Trends in Ecology & Evolution 35(7):561–572

Meuwissen TH, Hayes BJ, Goddard M (2001) Prediction of total genetic value using genome-wide dense marker maps. genetics 157(4):1819–1829

Miles A, Harding N (2016) scikit-allel: A Python package for exploring and analysing genetic variation data. Zenodo, 10.5281/zenodo.3238280

Mir C, Zerjal T, Combes V, et al (2013) Out of america: tracing the genetic footprints of the global diffusion of maize. Theoretical and Applied Genetics 126:2671–2682

Morgante M, Brunner S, Pea G, et al (2005) Gene duplication and exon shuffling by helitron-like transposons generate intraspecies diversity in maize. Nature Genetics 37(9):997–1002

Morgante M, De Paoli E, Radovic S (2007) Transposable elements and the plant pan-genomes. Current Opinion in Plant Biology 10(2):149–155

Nie S, Wang B, Ding H, et al (2021) Genome assembly of the Chinese maize elite inbred line RP125 and its EMS mutant collection provide new resources for maize genetics research and crop improvement. The Plant Journal 108(1):40–54. 10.1111/tpj.15421

Ogut F, Bian Y, Bradbury PJ, et al (2015) Joint-multiple family linkage analysis predicts within-family variation better than single-family analysis of the maize nested association mapping population. Heredity 114(6):552–563

Ondov BD, Treangen TJ, Melsted P, et al (2016) Mash: fast genome and metagenome distance estimation using MinHash. Genome Biology 17:132. 10.1186/s13059-016-0997-x

O’Leary NA, Cox E, Holmes JB, et al (2024) Exploring and retrieving sequence and metadata for species across the tree of life with ncbi datasets. Scientific data 11(1):732

Papatheodorou I, Fonseca NA, Keays M, et al (2018) Expression atlas: gene and protein expression across multiple studies and organisms. Nucleic acids research 46(D1):D246–D251

Qin P, Lu H, Du H, et al (2021) Pan-genome analysis of 33 genetically diverse rice accessions reveals hidden genomic variations. Cell 184(13):3542–3558

Qiu Y, O’Connor CH, Della Coletta R, et al (2021) Whole-genome variation of trans-posable element insertions in a maize diversity panel. G3: Genes, Genomes, Genetics 11(10):jkab238

Quinlan AR (2014) Bedtools: the swiss-army tool for genome feature analysis. Current protocols in bioinformatics 47(1):11–12

Ramstein GP, Jensen SE, Buckler ES (2019) Breaking the curse of dimensionality to identify causal variants in Breeding 4. Theoretical and Applied Genetics 132(3):559–567

SanMiguel P, Gaut BS, Tikhonov A, et al (1998) The paleontology of intergene retrotransposons of maize. Nature genetics 20(1):43–45

Satopaa V, Albrecht J, Irwin D, et al (2011) Finding a “kneedle” in a haystack: Detecting knee points in system behavior. In: 2011 31st international conference on distributed computing systems workshops, IEEE, pp 166–171

Schnable JC, Springer NM, Freeling M (2011) Differentiation of the maize subgenomes by genome dominance and both ancient and ongoing gene loss. Proceedings of the National Academy of Sciences 108(10):4069–4074

Schnable PS, Ware D, Fulton RS, et al (2009) The b73 maize genome: complexity, diversity, and dynamics. science 326(5956):1112–1115

Schreiber M, Jayakodi M, Stein N, et al (2024) Plant pangenomes for crop improvement, biodiversity and evolution. Nature Reviews Genetics 25(8):563–577

Sibbesen JA, Eizenga JM, Novak AM, et al (2023) Haplotype-aware pantranscriptome analyses using spliced pangenome graphs. Nature Methods 20(2):239–247

Song JM, Guan Z, Hu J, et al (2020) Eight high-quality genomes reveal pan-genome architecture and ecotype differentiation of Brassica napus. Nature Plants 6(1):34–45

Springer NM, Ying K, Fu Y, et al (2009) Maize inbreds exhibit high levels of copy number variation (cnv) and presence/absence variation (pav) in genome content. PLoS genetics 5(11):e1000734

Springer NM, Anderson SN, Andorf CM, et al (2018) The maize W22 genome provides a foundation for functional genomics and transposon biology. Nature Genetics 50(9):1282–1288. 10.1038/s41588-018-0158-0

Stahl EA, Dwyer G, Mauricio R, et al (1999) Dynamics of disease resistance polymorphism at the Rpm1 locus of Arabidopsis. Nature 400(6745):667–671

Stitzer MC, Anderson SN, Springer NM, et al (2021) The genomic ecosystem of transposable elements in maize. PLoS genetics 17(10):e1009768

Studer A, Zhao Q, Ross-Ibarra J, et al (2011) Identification of a functional transposon insertion in the maize domestication gene *tb1*. Nature Genetics 43(11):1160–1163

Sun S, Zhou Y, Chen J, et al (2018) Extensive intraspecific gene order and gene structural variations between Mo17 and other maize genomes. Nature Genetics 50(9):1289–1295. 10.1038/s41588-018-0182-0

Tajima F (1989) Statistical method for testing the neutral mutation hypothesis by DNA polymorphism. Genetics 123(3):585–595

Tang D, Jia Y, Zhang J, et al (2022) Genome evolution and diversity of wild and cultivated potatoes. Nature 606(7914):535–541

Tian T, Wang S, Yang S, et al (2023) Genome assembly and genetic dissection of a prominent drought-resistant maize germplasm. Nature Genetics 55(3):496–506. 10.1038/s41588-023-01297-y

Van Etten J, Stephens TG, Bhattacharya D (2023) A k-mer-based approach for phylogenetic classification of taxa in environmental genomic data. Systematic biology 72(5):1101–1118

Walkowiak S, Gao L, Monat C, et al (2020) Multiple wheat genomes reveal global variation in modern breeding. Nature 588(7837):277–283

Walley JW, Sartor RC, Shen Z, et al (2016) Integration of omic networks in a developmental atlas of maize. Science 353(6301):814–818. 10.1126/science.aag1125

Walsh JR, Woodhouse MR, Andorf CM, et al (2020) Tissue-specific gene expression and protein abundance patterns are associated with fractionation bias in maize. BMC Plant Biology 20:4

Wang B, Hou M, Shi J, et al (2023) De novo genome assembly and analyses of 12 founder inbred lines provide insights into maize heterosis. Nature Genetics 55(2):312–323. 10.1038/s41588-022-01283-w

Wang X, Weigel D, Smith LM (2013) Transposon variants and their effects on gene expression in Arabidopsis. PLoS Genetics 9(2):e1003255

Van de Weyer AL, Monteiro F, Furzer OJ, et al (2019) A species-wide inventory of NLR genes and alleles in Arabidopsis thaliana. Cell 178(5):1260–1272

Yang N, Xu XW, Wang RR, et al (2017) Contributions of zea mays subspecies mexicana haplotypes to modern maize. Nature communications 8(1):1874

Yang N, Liu J, Gao Q, et al (2019) Genome assembly of a tropical maize inbred line provides insights into structural variation and crop improvement. Nature genetics 51(6):1052–1059

Yang Q, Li Z, Li W, et al (2013) CACTA-like transposable element in ZmCCT attenuated photoperiod sensitivity and accelerated the postdomestication spread of maize. Proceedings of the National Academy of Sciences 110(42):16969–16974

Yates AD, Allen J, Amode RM, et al (2022) Ensembl genomes 2022: an expanding genome resource for non-vertebrates. Nucleic Acids Research 50(D1):D996–D1003

Zhang Y, Yang Z, He Y, et al (2024) Structural variation reshapes population gene expression and trait variation in 2,105 brassica napus accessions. Nature Genetics pp 1–13

Zhou Y, Minio A, Massonnet M, et al (2019) The population genetics of structural variants in grapevine domestication. Nature Plants 5(9):965–979

Zhou Y, Zhang Z, Bao Z, et al (2022) Graph pangenome captures missing heritability and empowers tomato breeding. Nature 606(7914):527–534

