## Supplementary Materials for "Structural Complexity in the Maize Pangenome Graph Is Generated by Transposable Elements and Sorted by Selection"

*Corresponding author(s). E-mail(s): ataul.haleem@uni-hohenheim.de;


Supplementary Figures S1–S7 and Supplementary Tables S1–S15 referred to in the main text. Section and figure numbers cited in the captions (Methods 3.2, 3.5; Figure 2) refer to the main text.

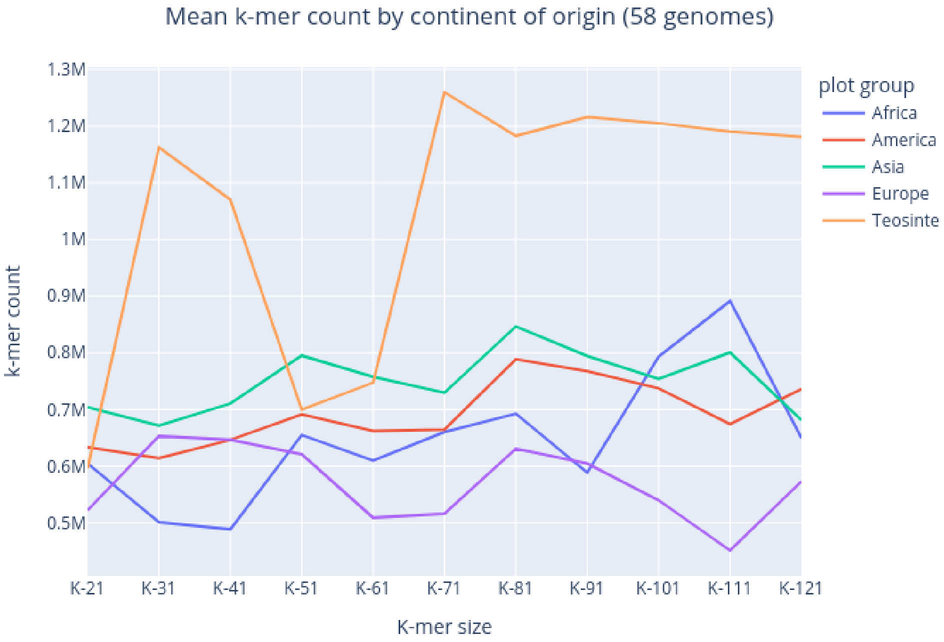


**Fig. S1** Mean number of distinct $k$-mers per assembly as a function of $k$-mer size for the 58-genome panel, grouped by continent of origin of the cultivar with the teosinte accession shown separately.

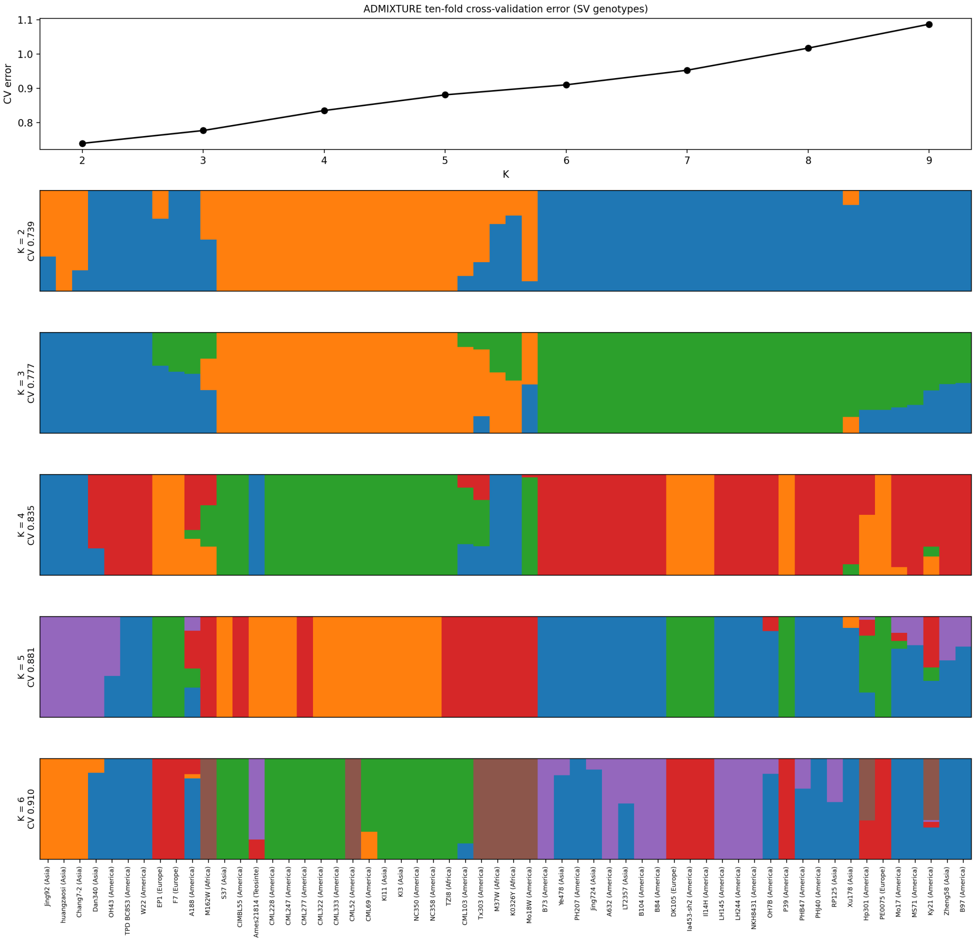


**Fig. S2** ADMIXTURE of the SV genotypes of the 58-genome panel for $K = 2$ to 6 (fixed seed), with the ten-fold cross-validation error for $K = 2$ to 9 (top); the continent of origin of the cultivar is given in parentheses and the genomes are ordered by their $K = 3$ membership. $K = 2$ separates a tropical from a temperate group, $K = 3$ adds the third group of the PCA (Figure 2), and higher $K$ subdivide these groups without support from the cross-validation error.

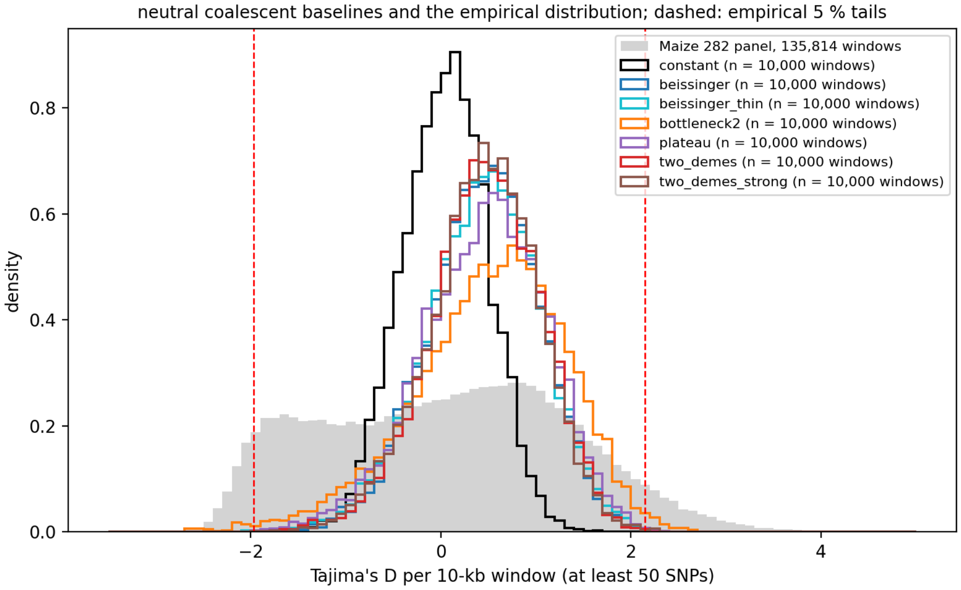


**Fig. S3** Tajima's $D$ per 10-kb window (at least 50 SNPs) in coalescent simulations of 277 genomes under neutral demographic models (Methods 3.5; 10,000 windows per model), compared with the 135,814 assessed windows of the Maize 282 panel (grey). Dashed lines: the empirical 5% thresholds of the scan ($D \leq -1.97$ and $D \geq 2.15$). Under every model fewer than 1% of the simulated windows fall below the lower line and fewer than 2% above the upper one; the models with altered recombination rate, the 10% bottleneck and the thinned two-deme model are omitted here and listed in Supplementary Table S12. The empirical SNPs are whole-genome sequencing calls (HapMap 3.2.1), not array genotypes, so array ascertainment does not shape their spectrum.

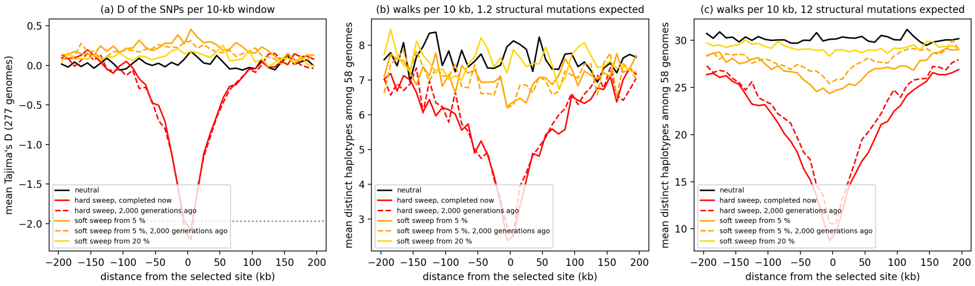


**Fig. S4** Coalescent simulations of completed selective sweeps (Methods 3.5; 100 replicates per scenario; means per 10-kb window as a function of the distance from the selected site). (a) Tajima's $D$ of the SNPs among 277 genomes; the dotted line is the lower threshold of the scan ($D = -1.97$). (b, c) Number of distinct haplotypes among 58 genomes, standing for the walks through a bubble, under a structural-mutation process with 1.2 (b) or 12 (c) expected mutations per window and $4N$ generations. A hard sweep (red) brings $D$ to $-2$ and the number of haplotypes to a third of the neutral value over about 100 kb; soft sweeps from an allele already at 5% (orange) or 20% (yellow) when selection begins leave $D$ near zero and remove a fifth of the haplotypes at most (Supplementary Table S13).

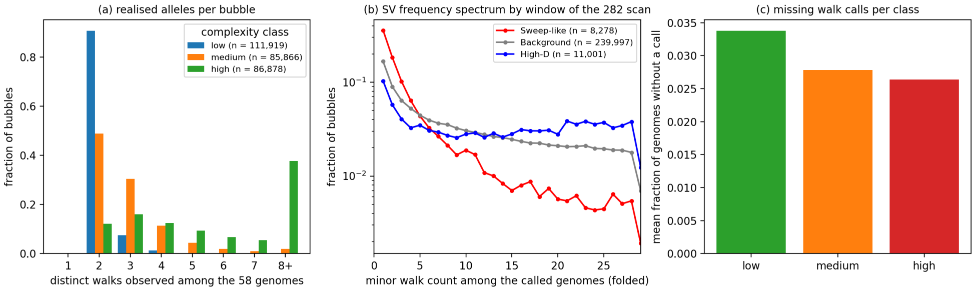


**Fig. S5** The pangenome graph as a frequency spectrum (Methods 3.5). (a) Distinct walks observed per bubble among the 58 genomes, by complexity class. (b) Folded frequency spectrum of the walks: fraction of bubbles whose minor walk (the rarer of the reference and the non-reference walk) is carried by the given number of called genomes, for the bubbles in sweep-like, background and high-$D$ 10-kb windows of the 282-panel scan (bubbles with at least 50 called genomes; logarithmic scale). (c) Mean fraction of genomes without a walk call per complexity class.

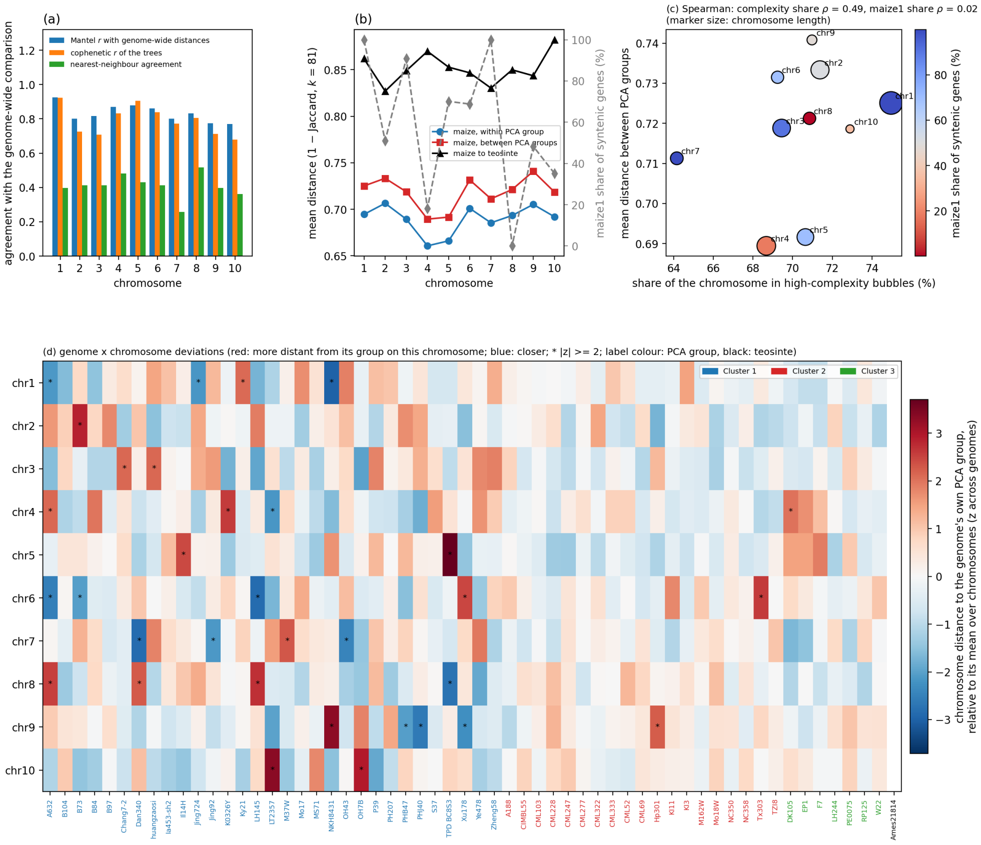


**Fig. S6** Chromosome-wise alignment-free comparison of the 58 genomes (scaled MinHash per chromosome, $k = 81$, scaled 1000; Methods 3.2). (a) Agreement of the distance matrix of each chromosome with the genome-wide one: Mantel correlation, cophenetic correlation of the average-linkage trees and share of genomes whose nearest neighbour on the chromosome is the genome-wide nearest neighbour. (b) Mean distance ($1-$ Jaccard) per chromosome among maize genomes within and between the three PCA groups of Figure 2a and between maize and teosinte; dashed grey line: share of maize1 among the syntenic genes of the chromosome (Walsh et al. 2020). (c) Mean distance between PCA groups against the share of the chromosome covered by high-complexity bubbles; colour: maize1 share; marker size: chromosome length. (d) For every genome (columns, coloured by PCA group, teosinte in black) and chromosome (rows), the mean standardised deviation of the chromosome's distance to the members of the genome's own group from the genome's mean over the ten chromosomes; red: more distant from its group on this chromosome, blue: closer; asterisks mark $|z| \geq 2$ (Supplementary Table S15).

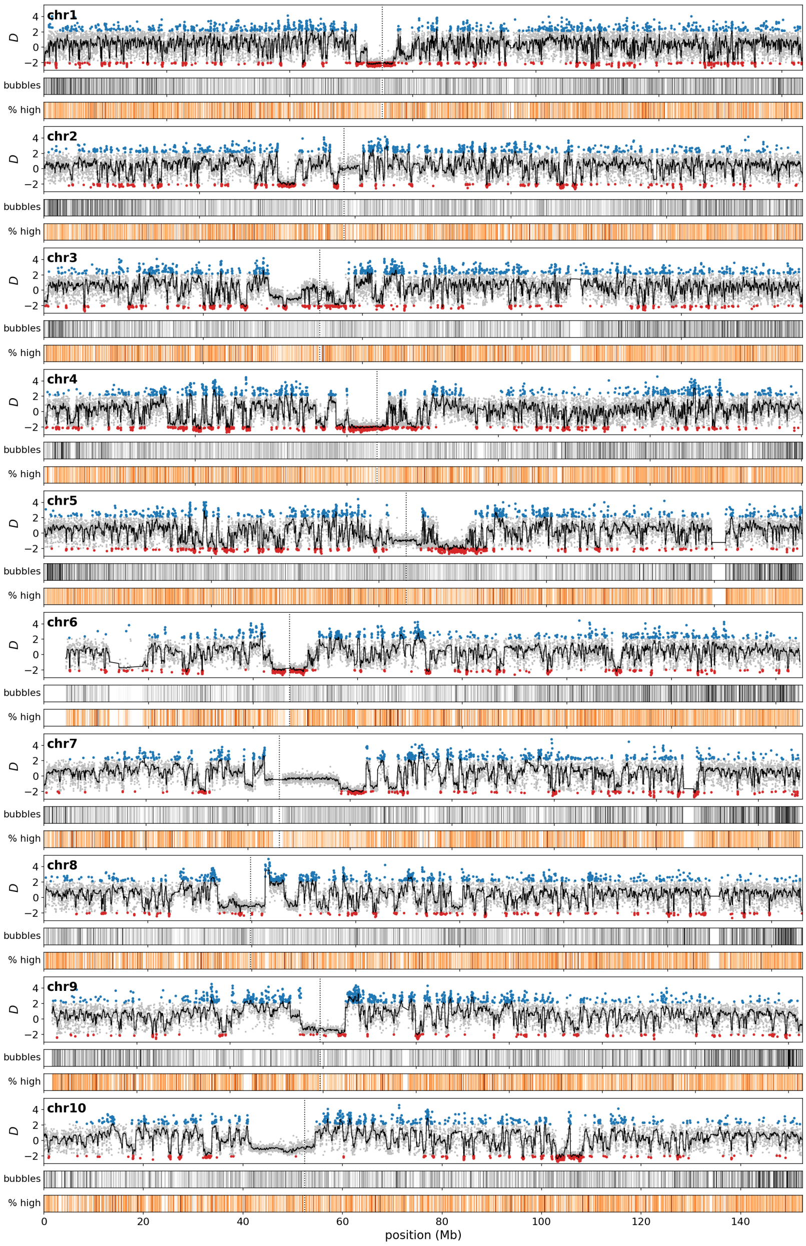


**Fig. S7** Genome-wide map of the two tails of Tajima's $D$ of the Maize 282 panel and of the density and complexity of the pangenome bubbles along the ten chromosomes of Zm-B73-REFERENCE-NAM-5.0. For each chromosome the track shows $D$ of the assessed 10-kb windows (grey; sweep-like windows red, high-$D$ windows blue) with a running median over 21 windows (black line); the two strips below give the number of bubbles per 100 kb (grey scale) and the share of high-complexity bubbles among them (orange scale, 0 to 100%). Dotted lines mark the centromeres (median position of the CentC repeats). The association between $D$ and bubble complexity reported in the text is a shift of distributions and is not expected to appear as a one-to-one correspondence of peaks.

**Table S1**: The 58-genome panel: NCBI assembly accession, cultivar, country and continent of origin of the cultivar (from its documented pedigree) and the sequencing project that produced the assembly.

| Accession | Cultivar | Country | Continent | Sequencing project |
| --- | --- | --- | --- | --- |
| GCA_009176585.1 | K0326Y | South Africa | Africa | Individual assembly |
| GCA_902166995.1 | M162W | South Africa | Africa | NAM founders (Hufford et al. 2021) |
| GCA_902167175.1 | M37W | South Africa | Africa | NAM founders (Hufford et al. 2021) |
| GCA_902167185.1 | TZI8 | Nigeria | Africa | NAM founders (Hufford et al. 2021) |
| GCA_014529475.1 | A188 | USA | America | Individual assembly |
| GCA_026229685.1 | A632 | USA | America | CAAS founder lines (Wang et al. 2023) |
| GCA_025175245.1 | Ames21814 | Mexico | America | Teosinte outgroup |
| GCA_910593975.1 | B104 | USA | America | Individual assembly |
| GCA_902167145.1 | B73 | USA | America | NAM founders (Hufford et al. 2021) |
| GCA_019095955.1 | B84 | USA | America | DOE JGI stiff-stalk (Bornowski et al. 2021) |
| GCA_902167075.1 | B97 | USA | America | NAM founders (Hufford et al. 2021) |
| GCA_027171705.3 | CIMBL55 | Mexico | America | Individual assembly |
| GCA_902167055.1 | CML103 | Mexico | America | NAM founders (Hufford et al. 2021) |
| GCA_902167155.1 | CML228 | Mexico | America | NAM founders (Hufford et al. 2021) |
| GCA_902166975.1 | CML247 | Mexico | America | NAM founders (Hufford et al. 2021) |
| GCA_902166985.1 | CML277 | Mexico | America | NAM founders (Hufford et al. 2021) |
| GCA_902167095.1 | CML322 | Mexico | America | NAM founders (Hufford et al. 2021) |
| GCA_902167025.1 | CML333 | Mexico | America | NAM founders (Hufford et al. 2021) |
| GCA_902373975.1 | CML52 | Mexico | America | NAM founders (Hufford et al. 2021) |
| GCA_902167135.1 | CML69 | Mexico | America | NAM founders (Hufford et al. 2021) |
| GCA_902167085.1 | Hp301 | USA | America | NAM founders (Hufford et al. 2021) |
| GCA_016432965.1 | Ia453-sh2 | USA | America | Individual assembly |
| GCA_902167065.1 | Il14H | USA | America | NAM founders (Hufford et al. 2021) |
| GCA_902167045.1 | Ky21 | USA | America | NAM founders (Hufford et al. 2021) |
| GCA_019095975.1 | LH145 | USA | America | DOE JGI stiff-stalk (Bornowski et al. 2021) |
| GCA_905067065.1 | LH244 | USA | America | Individual assembly |
| GCA_902167375.1 | MS71 | USA | America | NAM founders (Hufford et al. 2021) |
| GCA_003185045.1 | Mo17 | USA | America | Individual assembly |
| GCA_902167165.1 | Mo18W | USA | America | NAM founders (Hufford et al. 2021) |
| GCA_902167005.1 | NC350 | USA | America | NAM founders (Hufford et al. 2021) |
| GCA_902167035.1 | NC358 | USA | America | NAM founders (Hufford et al. 2021) |
| GCA_019096025.1 | NKH8431 | USA | America | DOE JGI stiff-stalk (Bornowski et al. 2021) |
| GCA_902167015.1 | OH43 | USA | America | NAM founders (Hufford et al. 2021) |
| GCA_902166955.1 | OH7B | USA | America | NAM founders (Hufford et al. 2021) |
| GCA_902166965.1 | P39 | USA | America | NAM founders (Hufford et al. 2021) |
| GCA_026226635.1 | PH207 | USA | America | CAAS founder lines (Wang et al. 2023) |
| GCA_019096015.1 | PHB47 | USA | America | DOE JGI stiff-stalk (Bornowski et al. 2021) |
| GCA_019095995.1 | PHJ40 | USA | America | DOE JGI stiff-stalk (Bornowski et al. 2021) |
| GCA_030347615.1 | TPD BC8S3 | USA | America | Individual assembly |
| GCA_902167205.1 | Tx303 | USA | America | NAM founders (Hufford et al. 2021) |
| GCA_001644905.2 | W22 | USA | America | Individual assembly |
| GCA_026229665.1 | Chang7-2 | China | Asia | CAAS founder lines (Wang et al. 2023) |
| GCA_024505845.1 | Dan340 | China | Asia | Individual assembly |
| GCA_026226705.1 | Jing724 | China | Asia | CAAS founder lines (Wang et al. 2023) |
| GCA_026226695.1 | Jing92 | China | Asia | CAAS founder lines (Wang et al. 2023) |
| GCA_902167115.1 | KI11 | Thailand | Asia | NAM founders (Hufford et al. 2021) |
| GCA_902167105.1 | KI3 | Thailand | Asia | NAM founders (Hufford et al. 2021) |
| GCA_029775835.1 | LT2357 | China | Asia | Individual assembly |
| GCA_024718635.1 | RP125 | China | Asia | Individual assembly |
| GCA_026226675.1 | S37 | China | Asia | CAAS founder lines (Wang et al. 2023) |
| GCA_026226095.1 | Xu178 | China | Asia | CAAS founder lines (Wang et al. 2023) |
| GCA_026226105.1 | Ye478 | China | Asia | CAAS founder lines (Wang et al. 2023) |
| GCA_026226085.1 | Zheng58 | China | Asia | CAAS founder lines (Wang et al. 2023) |
| GCA_026228945.1 | huangzaosi | China | Asia | CAAS founder lines (Wang et al. 2023) |
| GCA_003709335.1 | DK105 | Germany | Europe | European Flint (Haberer et al. 2020) |
| GCA_001984235.2 | EP1 | Spain | Europe | European Flint (Haberer et al. 2020) |
| GCA_001990705.1 | F7 | France | Europe | European Flint (Haberer et al. 2020) |
| GCA_003704525.1 | PE0075 | Germany | Europe | European Flint (Haberer et al. 2020) |

**Table S2**: Assembly quality of the 58-genome panel: QUAST contig count, total length (Mb), N50 (Mb) and Ns per 100 kbp, and BUSCO v5.5.0 (embryophyta_odb10) complete, duplicated and missing percentages.

| Cultivar | Accession | Contigs | Length (Mb) | N50 (Mb) | Ns/100 kbp | BUSCO C (%) | BUSCO D (%) | BUSCO M (%) |
| --- | --- | --- | --- | --- | --- | --- | --- | --- |
| K0326Y | GCA_009176585.1 | 673 | 2160.7 | 227.8 | 503.8 | 98.1 | 10.2 | 1.0 |
| M162W | GCA_902166995.1 | 796 | 2184.3 | 220.5 | 174.7 | 98.0 | 9.5 | 1.1 |
| M37W | GCA_902167175.1 | 739 | 2192.4 | 223.9 | 86.8 | 97.9 | 9.7 | 1.1 |
| TZI8 | GCA_902167185.1 | 1548 | 2271.0 | 220.6 | 566.5 | 98.1 | 10.6 | 0.8 |
| A188 | GCA_014529475.1 | 998 | 2246.9 | 229.3 | 495.2 | 98.3 | 9.8 | 1.0 |
| A632 | GCA_026229685.1 | 2281 | 2199.3 | 223.2 | 4239.8 | 96.0 | 10.0 | 2.6 |
| Ames21814 | GCA_025175245.1 | 428 | 2435.2 | 245.3 | 0.4 | 98.3 | 9.9 | 1.0 |
| B104 | GCA_910593975.1 | 675 | 2160.3 | 223.1 | 285.4 | 98.0 | 9.5 | 1.1 |
| B73 | GCA_902167145.1 | 685 | 2182.1 | 226.4 | 174.5 | 98.2 | 9.4 | 0.9 |
| B84 | GCA_019095955.1 | 291 | 2131.4 | 218.2 | 555.5 | 98.1 | 9.9 | 1.0 |
| B97 | GCA_902167075.1 | 800 | 2193.1 | 220.3 | 156.3 | 98.1 | 9.9 | 1.0 |
| CIMBL55 | GCA_027171705.3 | 113 | 2158.6 | 223.6 | 439.3 | 98.1 | 10.1 | 1.0 |
| CML103 | GCA_902167055.1 | 632 | 2162.4 | 221.3 | 240.8 | 97.7 | 8.9 | 1.2 |
| CML228 | GCA_902167155.1 | 1533 | 2300.8 | 229.4 | 1206.5 | 98.0 | 12.4 | 1.1 |
| CML247 | GCA_902166975.1 | 1069 | 2214.8 | 223.7 | 459.5 | 98.3 | 9.7 | 0.9 |
| CML277 | GCA_902166985.1 | 906 | 2190.8 | 218.9 | 426.4 | 98.1 | 9.6 | 1.0 |
| CML322 | GCA_902167095.1 | 1268 | 2219.2 | 220.4 | 144.2 | 98.2 | 9.7 | 0.8 |
| CML333 | GCA_902167025.1 | 1092 | 2231.3 | 222.7 | 145.7 | 98.1 | 10.0 | 1.0 |
| CML52 | GCA_902373975.1 | 1682 | 2307.7 | 226.0 | 935.8 | 97.8 | 12.7 | 1.1 |
| CML69 | GCA_902167135.1 | 1331 | 2224.9 | 226.3 | 296.2 | 98.0 | 9.5 | 0.9 |
| Hp301 | GCA_902167085.1 | 395 | 2141.0 | 221.9 | 198.3 | 98.2 | 9.5 | 0.9 |
| Ia453-sh2 | GCA_016432965.1 | 8450 | 2285.8 | 222.2 | 2846.2 | 98.2 | 10.2 | 0.7 |
| Il14H | GCA_902167065.1 | 282 | 2124.5 | 223.9 | 158.4 | 98.0 | 9.3 | 1.1 |
| Ky21 | GCA_902167045.1 | 647 | 2171.7 | 222.0 | 306.3 | 98.2 | 9.5 | 0.9 |
| LH145 | GCA_019095975.1 | 1584 | 2181.9 | 219.3 | 969.4 | 98.1 | 11.4 | 1.0 |
| LH244 | GCA_905067065.1 | 10 | 2147.7 | 225.5 | 1866.8 | 97.9 | 9.0 | 1.2 |
| MS71 | GCA_902167375.1 | 1012 | 2214.0 | 227.1 | 229.7 | 98.1 | 10.5 | 1.0 |
| Mo17 | GCA_003185045.1 | 2203 | 2182.6 | 220.4 | 1610.7 | 97.8 | 10.6 | 1.3 |
| Mo18W | GCA_902167165.1 | 1076 | 2223.2 | 224.7 | 338.1 | 98.0 | 9.6 | 0.9 |
| NC350 | GCA_902167005.1 | 1379 | 2290.5 | 223.2 | 71.9 | 97.9 | 9.2 | 1.0 |
| NC358 | GCA_902167035.1 | 1313 | 2227.4 | 222.1 | 174.8 | 98.0 | 9.5 | 0.9 |
| NKH8431 | GCA_019096025.1 | 380 | 2125.1 | 212.8 | 765.1 | 98.0 | 9.5 | 1.1 |
| OH43 | GCA_902167015.1 | 757 | 2176.5 | 221.9 | 120.6 | 98.0 | 9.5 | 0.9 |
| OH7B | GCA_902166955.1 | 615 | 2164.8 | 222.4 | 406.8 | 98.2 | 9.8 | 1.0 |
| P39 | GCA_902166965.1 | 413 | 2138.7 | 224.0 | 117.0 | 98.0 | 9.5 | 1.2 |
| PH207 | GCA_026226635.1 | 1533 | 2189.2 | 222.5 | 3296.8 | 97.7 | 9.7 | 1.2 |
| PHB47 | GCA_019096015.1 | 930 | 2155.6 | 212.8 | 1349.3 | 98.0 | 9.9 | 1.1 |
| PHJ40 | GCA_019095995.1 | 1547 | 2153.8 | 202.6 | 1254.6 | 98.1 | 10.1 | 0.9 |
| TPD BC8S3 | GCA_030347615.1 | 128 | 2112.1 | 223.0 | 19.4 | 98.1 | 9.4 | 0.8 |
| Tx303 | GCA_902167205.1 | 1045 | 2215.8 | 222.5 | 314.4 | 98.2 | 9.8 | 0.9 |
| W22 | GCA_001644905.2 | 191 | 2133.9 | 222.6 | 1903.8 | 97.9 | 9.2 | 1.1 |
| Chang7-2 | GCA_026229665.1 | 2910 | 2293.2 | 238.7 | 10445.4 | 95.1 | 9.4 | 3.2 |
| Dan340 | GCA_024505845.1 | 2223 | 2345.8 | 222.8 | 22.2 | 98.1 | 12.7 | 0.9 |
| Jing724 | GCA_026226705.1 | 2042 | 2220.8 | 226.8 | 4281.5 | 96.9 | 10.2 | 1.9 |
| Jing92 | GCA_026226695.1 | 1183 | 2175.7 | 224.3 | 1506.2 | 97.6 | 9.5 | 1.3 |
| KI11 | GCA_902167115.1 | 1398 | 2273.8 | 224.8 | 121.3 | 98.3 | 9.5 | 0.9 |
| KI3 | GCA_902167105.1 | 1165 | 2215.9 | 228.3 | 392.4 | 98.1 | 9.6 | 1.0 |
| LT2357 | GCA_029775835.1 | 10 | 2106.9 | 222.0 | 10.8 | 98.1 | 9.5 | 0.9 |
| RP125 | GCA_024718635.1 | 182 | 2191.1 | 220.5 | 1.1 | 97.7 | 9.5 | 1.1 |
| S37 | GCA_026226675.1 | 2930 | 2304.4 | 230.5 | 9397.6 | 94.7 | 10.5 | 3.9 |
| Xu178 | GCA_026226095.1 | 2408 | 2261.9 | 228.0 | 9312.0 | 95.1 | 9.2 | 3.1 |
| Ye478 | GCA_026226105.1 | 2347 | 2262.4 | 221.8 | 10295.9 | 95.4 | 9.2 | 2.9 |
| Zheng58 | GCA_026226085.1 | 2390 | 2246.9 | 224.1 | 7361.3 | 96.1 | 9.7 | 1.9 |
| huangzaosi | GCA_026228945.1 | 3456 | 2309.7 | 227.5 | 6032.0 | 96.9 | 9.8 | 2.2 |
| DK105 | GCA_003709335.1 | 972 | 2288.2 | 239.5 | 626.2 | 98.4 | 9.2 | 0.8 |
| EP1 | GCA_001984235.2 | 54146 | 2452.8 | 250.0 | 1038.9 | 98.0 | 9.5 | 1.1 |
| F7 | GCA_001990705.1 | 58548 | 2391.3 | 237.3 | 1071.3 | 98.0 | 9.7 | 1.0 |
| PE0075 | GCA_003704525.1 | 797 | 2198.5 | 229.1 | 667.1 | 98.2 | 9.4 | 0.9 |

**Table S3**: Distribution of the overlaps of each TE superfamily over the four complexity classes (percentage of all overlaps of the superfamily).

| TE superfamily | High Complexity | Low Complexity | Medium Complexity | Highly Conserved |
| --- | --- | --- | --- | --- |
| target_site_duplication | 78.35 | 1.02 | 6.32 | 14.32 |
| long_terminal_repeat | 76.86 | 2.66 | 8.41 | 12.07 |
| CACTA_TIR_transposon | 68.55 | 2.83 | 6.27 | 22.35 |
| Mutator_TIR_transposon | 65.61 | 4.16 | 5.81 | 24.42 |
| Copia_LTR_retrotransposon | 61.11 | 4.21 | 6.21 | 28.47 |
| LTR_retrotransposon | 60.54 | 2.54 | 5.61 | 31.31 |
| repeat_region | 59.69 | 6.14 | 9.09 | 25.08 |
| helitron | 58.7 | 4.88 | 5.67 | 30.75 |
| hAT_TIR_transposon | 58.12 | 5.21 | 6.79 | 29.88 |
| Gypsy_LTR_retrotransposon | 56.85 | 5.0 | 6.9 | 31.25 |
| PIF_Harbinger_TIR_transposon | 54.51 | 5.98 | 8.39 | 31.12 |
| Tc1_Mariner_TIR_transposon | 52.61 | 3.68 | 5.7 | 38.01 |
| L1_LINE_retrotransposon | 46.47 | 8.35 | 7.03 | 38.15 |
| centromeric_repeat | 46.22 | 2.58 | 3.99 | 47.21 |
| subtelomere | 42.68 | 4.19 | 8.59 | 44.54 |
| low_complexity | 40.52 | 11.76 | 6.54 | 41.18 |
| LINE_element | 34.91 | 10.98 | 7.59 | 46.52 |
| rDNA_intergenic_spacer_element | 26.67 | 5.01 | 16.26 | 52.06 |
| RTE_LINE_retrotransposon | 24.99 | 11.29 | 6.88 | 56.84 |
| knob | 22.37 | 7.47 | 9.13 | 61.02 |

**Table S4**: GO terms enriched among the 13,958 genes found only in high-complexity bubbles and among the 5,700 genes found only in highly conserved intervals (one-sided Fisher's exact test on the annotation counts, Benjamini–Hochberg q at most 0.05). Gene set: genes found only in high-complexity bubbles (high-complexity only) or only in highly conserved intervals (conserved only); in set and background: annotations of the term among the annotations of the gene set and among all annotations; fold enrichment and q.

| Gene set | GO ID | Aspect | Term | In set | Background | Fold | q |
| --- | --- | --- | --- | --- | --- | --- | --- |
| high-complexity only | GO:0016929 | MF | deSUMOylase activity | 57 | 71 | 4.2 | 2.9e-11 |
| high-complexity only | GO:0016926 | BP | protein desumoylation | 57 | 71 | 4.2 | 2.9e-11 |
| high-complexity only | GO:0006310 | BP | DNA recombination | 53 | 72 | 3.8 | 1.6e-09 |
| high-complexity only | GO:0030527 | MF | structural constituent of chromatin | 82 | 157 | 2.7 | 1.9e-09 |
| high-complexity only | GO:0046983 | MF | protein dimerization activity | 185 | 526 | 1.8 | 2.9e-09 |
| high-complexity only | GO:0006281 | BP | DNA repair | 81 | 168 | 2.5 | 3.5e-08 |
| high-complexity only | GO:0000786 | CC | nucleosome | 80 | 170 | 2.5 | 9.4e-08 |
| high-complexity only | GO:0006260 | BP | DNA replication | 65 | 133 | 2.6 | 1.1e-06 |
| high-complexity only | GO:0008234 | MF | cysteine-type peptidase activity | 35 | 50 | 3.7 | 6.6e-06 |
| high-complexity only | GO:0048507 | BP | meristem development | 31 | 40 | 4.1 | 7.1e-06 |
| high-complexity only | GO:0010073 | BP | meristem maintenance | 31 | 42 | 3.9 | 1.4e-05 |
| high-complexity only | GO:0046982 | MF | protein heterodimerization activity | 61 | 142 | 2.2 | 7.6e-05 |
| high-complexity only | GO:0004867 | MF | serine-type endopeptidase inhibitor activity | 36 | 65 | 2.9 | 2.0e-04 |
| high-complexity only | GO:0008270 | MF | zinc ion binding | 231 | 850 | 1.4 | 3.5e-04 |
| high-complexity only | GO:0032196 | BP | transposition | 20 | 23 | 4.5 | 3.5e-04 |
| high-complexity only | GO:0004364 | MF | glutathione transferase activity | 50 | 114 | 2.3 | 3.5e-04 |
| high-complexity only | GO:0006749 | BP | glutathione metabolic process | 41 | 84 | 2.6 | 3.5e-04 |
| high-complexity only | GO:0004601 | MF | peroxidase activity | 107 | 330 | 1.7 | 3.8e-04 |
| high-complexity only | GO:0009611 | BP | response to wounding | 36 | 69 | 2.7 | 3.8e-04 |
| high-complexity only | GO:0003677 | MF | DNA binding | 371 | 1487 | 1.3 | 3.8e-04 |
| high-complexity only | GO:0004803 | MF | transposase activity | 20 | 27 | 3.9 | 1.3e-03 |
| high-complexity only | GO:0006313 | BP | DNA transposition | 20 | 27 | 3.9 | 1.3e-03 |
| high-complexity only | GO:0003676 | MF | nucleic acid binding | 102 | 324 | 1.6 | 1.4e-03 |
| high-complexity only | GO:0007346 | BP | regulation of mitotic cell cycle | 19 | 25 | 4.0 | 1.6e-03 |
| high-complexity only | GO:0016787 | MF | hydrolase activity | 66 | 186 | 1.9 | 2.2e-03 |
| high-complexity only | GO:0006979 | BP | response to oxidative stress | 96 | 309 | 1.6 | 3.3e-03 |
| high-complexity only | GO:0005576 | CC | extracellular region | 75 | 234 | 1.7 | 9.2e-03 |
| high-complexity only | GO:0003849 | MF | 3-deoxy-7-phosphoheptulonate synthase activity | 18 | 28 | 3.4 | 1.0e-02 |

| Gene set | GO ID | Aspect | Term | In set | Background | Fold | q |
|---|---|---|---|---|---|---|---|
| high-complexity only | GO:0005730 | CC | nucleolus | 69 | 220 | 1.6 | 2.5e-02 |
| high-complexity only | GO:0009733 | BP | response to auxin | 56 | 168 | 1.7 | 2.5e-02 |
| high-complexity only | GO:0030410 | MF | nicotianamine synthase activity | 14 | 20 | 3.7 | 2.6e-02 |
| high-complexity only | GO:0030418 | BP | nicotianamine biosynthetic process | 14 | 20 | 3.7 | 2.6e-02 |
| high-complexity only | GO:0016844 | MF | strictosidine synthase activity | 13 | 18 | 3.8 | 3.3e-02 |
| high-complexity only | GO:0070897 | BP | transcription preinitiation complex assembly | 18 | 33 | 2.9 | 3.8e-02 |
| high-complexity only | GO:0020037 | MF | heme binding | 168 | 662 | 1.3 | 4.5e-02 |
| high-complexity only | GO:0045735 | MF | nutrient reservoir activity | 18 | 34 | 2.8 | 4.6e-02 |
| conserved only | GO:0003700 | MF | DNA-binding transcription factor activity | 288 | 1421 | 1.7 | 7.2e-13 |
| conserved only | GO:0006355 | BP | regulation of DNA-templated transcription | 306 | 1647 | 1.6 | 5.4e-10 |
| conserved only | GO:0003680 | MF | minor groove of adenine-thymine-rich DNA binding | 19 | 45 | 3.6 | 1.0e-02 |
| conserved only | GO:0000145 | CC | exocyst | 28 | 90 | 2.7 | 1.1e-02 |
| conserved only | GO:0000786 | CC | nucleosome | 42 | 170 | 2.1 | 1.1e-02 |
| conserved only | GO:0004857 | MF | enzyme inhibitor activity | 23 | 67 | 2.9 | 1.1e-02 |
| conserved only | GO:0006887 | BP | exocytosis | 29 | 99 | 2.5 | 1.1e-02 |
| conserved only | GO:0043565 | MF | sequence-specific DNA binding | 79 | 407 | 1.7 | 1.2e-02 |
| conserved only | GO:0030527 | MF | structural constituent of chromatin | 39 | 157 | 2.1 | 1.2e-02 |
| conserved only | GO:0003735 | MF | structural constituent of ribosome | 142 | 854 | 1.4 | 1.7e-02 |
| conserved only | GO:0009055 | MF | electron transfer activity | 42 | 180 | 2.0 | 1.7e-02 |
| conserved only | GO:0005802 | CC | trans-Golgi network | 34 | 134 | 2.2 | 1.8e-02 |
| conserved only | GO:0030244 | BP | cellulose biosynthetic process | 20 | 60 | 2.8 | 2.1e-02 |
| conserved only | GO:0005840 | CC | ribosome | 114 | 681 | 1.4 | 4.4e-02 |
| conserved only | GO:0015297 | MF | antiporter activity | 31 | 127 | 2.1 | 4.8e-02 |

**Table S5**: GO terms enriched among the genes of the sweep-like 10-kb windows (one-sided Fisher's exact test against the genes of the background windows, Benjamini–Hochberg $q \leq 0.1$; terms with $q \leq 0.05$ are reported in the text).

| GO ID | Aspect | Term | Genes in set | Genes in background | Fold | $q$ |
|---|---|---|---|---|---|---|
| GO:0016844 | MF | strictosidine synthase activity | 6 | 12 | 17.4 | 0.001 |
| GO:0003676 | MF | nucleic acid binding | 23 | 315 | 2.5 | 0.004 |
| GO:0005829 | CC | cytosol | 44 | 899 | 1.7 | 0.017 |
| GO:0030015 | CC | CCR4-NOT core complex | 5 | 22 | 7.9 | 0.017 |
| GO:0030014 | CC | CCR4-NOT complex | 5 | 24 | 7.3 | 0.019 |
| GO:0009793 | BP | embryo development ending in seed dormancy | 5 | 25 | 7.0 | 0.019 |
| GO:0000160 | BP | phosphorelay signal transduction system | 7 | 66 | 3.7 | 0.052 |
| GO:0000278 | BP | mitotic cell cycle | 7 | 70 | 3.5 | 0.055 |
| GO:1990904 | CC | ribonucleoprotein complex | 6 | 54 | 3.9 | 0.055 |
| GO:0009058 | BP | biosynthetic process | 7 | 72 | 3.4 | 0.055 |
| GO:0000932 | CC | P-body | 6 | 55 | 3.8 | 0.055 |
| GO:0071011 | CC | precatalytic spliceosome | 5 | 45 | 3.9 | 0.090 |
| GO:0042254 | BP | ribosome biogenesis | 5 | 46 | 3.8 | 0.090 |

**Table S6**: Sensitivity of the comparison between the tails of the scan and the background windows to the window size (Tajima's $D$ of the 282 panel in the lowest and highest 5 % of the windows with at least 50 SNPs per 10 kb).

| Statistic (sweep-like / background / high-D) | 10 kb | 100 kb | 1 Mb |
|---|---|---|---|
| Windows | 6,791 / 122,232 / 6,791 | 963 / 17,329 / 963 | 105 / 1,883 / 105 |
| Windows containing a bubble (%) | 54.6 / 55.0 / 51.8 | 94.5 / 93.0 / 89.1 | 100.0 / 100.0 / 100.0 |
| Bubbles per window (median) | 1 / 1 / 1 | 12 / 13 / 9 | 123 / 130 / 102 |
| Mean complexity per bubble (median over windows) | 0.500 / 0.600 / 0.600 | 0.506 / 0.556 / 0.580 | 0.508 / 0.550 / 0.560 |

| Statistic (sweep-like / background / high-D) | 10 kb | 100 kb | 1 Mb |
| --- | --- | --- | --- |
| High-complexity bubbles (%) | 23.6 / 30.6 / 37.2 | 23.1 / 30.9 / 35.4 | 23.5 / 31.0 / 32.2 |
| Low-complexity bubbles (%) | 50.2 / 39.2 / 31.6 | 49.5 / 38.7 / 34.9 | 48.5 / 38.8 / 37.7 |
| TE-overlapping bubbles (%) | 77.7 / 58.3 / 67.2 | 84.3 / 58.4 / 69.9 | 86.7 / 58.4 / 72.4 |
| Longest path of the bubbles (median bp) | 1,872 / 743 / 1,059 | 3,326 / 747 / 1,224 | 3,989 / 739 / 1,482 |
| Pericentromeric windows (%) | 43 / 23 / 23 | 53 / 18 / 30 | 72 / 16 / 45 |

**Table S7**: Nucleotide diversity and Tajima's $D$ of the 282-panel SNPs that fall inside bubbles of each complexity class and inside the conserved intervals (pooled over chromosomes 1–10; 95 % intervals from 200 block-bootstrap replicates over chromosome arms).

| Class | Length (Mb) | SNPs | SNPs per kb | pi per bp (x 1e-3) | Tajima's D |
| --- | --- | --- | --- | --- | --- |
| high-complexity bubbles | 1,503 | 19,470,163 | 13.0 | 1.94 (1.88–1.99) | 0.25 (0.20–0.30) |
| medium-complexity bubbles | 110 | 1,256,185 | 11.4 | 1.48 (1.36–1.60) | -0.16 (-0.27—0.03) |
| low-complexity bubbles | 22 | 268,719 | 12.2 | 1.50 (1.33–1.67) | -0.25 (-0.38—0.13) |
| conserved intervals | 496 | 17,459,412 | 35.2 | 4.99 (4.54–5.38) | 0.20 (0.13–0.27) |

**Table S8**: The comparison of Supplementary Table S8 repeated with the scan restricted to the temperate lines of the 282 panel (10-kb windows; tail / background).

| Tail | Windows (tail / background) | With a bubble (%) | Complexity per bubble | High-complexity bubbles (%) | TE-overlapping bubbles (%) | p complexit[illegible] |
| --- | --- | --- | --- | --- | --- | --- |
| Sweep-like | 6,708 / 120,737 | 55.5 / 55.2 | 0.520 / 0.600 | 25.3 / 30.6 | 76.5 / 58.3 | 5.3e-56 |
| High-D | 6,708 / 120,737 | 53.7 / 55.2 | 0.600 / 0.600 | 36.4 / 30.6 | 66.6 / 58.3 | 2.7e-48 |

**Table S9**: Tajima's $D$ per 10-kb window (at least 50 SNPs) in coalescent simulations of 277 haploid genomes under neutral demographic models (100 replicates of 1 Mb per model; mutation rate $3 \times 10^{-8}$ and recombination rate $5 \times 10^{-9}$ per bp and generation unless stated; Methods 3.5), compared with the assessed windows of the 282 panel: mean, standard deviation, quantiles of $D$, and the share of windows beyond the empirical 5 % thresholds of the scan ($D \leq -1.97$ and $D \geq 2.15$).

| Model | Windows | Mean D | SD | 0.5 % | 2.5 % | 97.5 % | 99.5 % | D at most -1.97 | D at [illegible] 2.15 |
| --- | --- | --- | --- | --- | --- | --- | --- | --- | --- |
| bottleneck to 5 %, growth (Beissinger et al. 2016) | 10,000 | 0.45 | 0.58 | -1.17 | -0.73 | 1.51 | 1.82 | 0.000 | 0.001 |
| bottleneck to 5 %, growth, r = 1e-9 | 5,000 | 0.40 | 0.87 | -1.74 | -1.32 | 2.02 | 2.56 | 0.001 | 0.018 |
| bottleneck to 5 %, growth, r = 2e-8 | 5,000 | 0.47 | 0.37 | -0.59 | -0.32 | 1.14 | 1.30 | 0.000 | 0.000 |
| as above, SNPs thinned to the HapMap density | 10,000 | 0.44 | 0.61 | -1.33 | -0.83 | 1.56 | 1.88 | 0.000 | 0.000 |
| bottleneck to 10 %, growth | 10,000 | 0.25 | 0.51 | -1.13 | -0.80 | 1.22 | 1.51 | 0.000 | 0.000 |
| bottleneck to 2 %, growth | 10,000 | 0.51 | 0.81 | -2.01 | -1.28 | 1.87 | 2.24 | 0.006 | 0.009 |
| constant N = 123,000 | 10,000 | 0.04 | 0.45 | -1.11 | -0.83 | 0.90 | 1.17 | 0.000 | 0.000 |
| bottleneck to 5 % held 1,000 generations, growth | 10,000 | 0.45 | 0.66 | -1.45 | -0.96 | 1.63 | 1.93 | 0.000 | 0.001 |
| two demes since 4,000 generations (m = 1e-4) | 10,000 | 0.46 | 0.58 | -1.27 | -0.75 | 1.52 | 1.80 | 0.000 | 0.000 |
| two demes since 8,000 generations (m = 1e-5) | 10,000 | 0.45 | 0.58 | -1.16 | -0.76 | 1.51 | 1.86 | 0.000 | 0.001 |
| two demes, SNPs thinned | 10,000 | 0.46 | 0.60 | -1.18 | -0.77 | 1.57 | 1.89 | 0.000 | 0.001 |
| Maize 282 panel (assessed windows) | 135,814 | 0.05 | 1.29 | -2.35 | -2.12 | 2.50 | 3.21 | 0.050 | 0.050 |

**Table S10**: Coalescent simulations of completed selective sweeps (100 replicates per scenario, 400-kb segments; $N = 100{,}000$, $s = 0.005$, Methods 3.5): mean Tajima's $D$ of the SNPs among 277 genomes per 10-kb window and the share of windows below the lower threshold of the scan, and the mean number of distinct haplotypes (walks) that 58 genomes realise per 10-kb window under a structural-mutation process with 0.1, 1.2 or 12 expected mutations per window and $4N$ generations, within 10 kb of the selected site and 150 to 200 kb away.

| Scenario | Distance (kb) | Mean D | Share D at most -1.97 | Walks (0.1) | Walks (1.2) | Walks (12) |
|---|---|---|---|---|---|---|
| neutral | below 10 | 0.13 | 0.00 | 1.6 | 8.0 | 30.1 |
| neutral | 150 to 200 | 0.03 | 0.00 | 1.6 | 7.6 | 30.2 |
| hard sweep, completed now | below 10 | -2.03 | 0.69 | 1.2 | 2.5 | 9.2 |
| hard sweep, completed now | 150 to 200 | 0.11 | 0.00 | 1.6 | 7.0 | 26.4 |
| hard sweep, completed 2,000 generations ago | below 10 | -2.15 | 0.75 | 1.2 | 2.7 | 10.6 |
| hard sweep, completed 2,000 generations ago | 150 to 200 | 0.06 | 0.00 | 1.5 | 6.8 | 27.0 |
| soft sweep from 5 % standing variation | below 10 | 0.37 | 0.00 | 1.5 | 6.3 | 24.5 |
| soft sweep from 5 % standing variation | 150 to 200 | 0.13 | 0.00 | 1.6 | 7.4 | 28.6 |
| soft sweep from 5 %, completed 2,000 generations ago | below 10 | 0.30 | 0.00 | 1.6 | 6.2 | 25.6 |
| soft sweep from 5 %, completed 2,000 generations ago | 150 to 200 | 0.12 | 0.00 | 1.5 | 7.3 | 28.7 |
| soft sweep from 20 % standing variation | below 10 | 0.16 | 0.00 | 1.6 | 7.5 | 28.6 |
| soft sweep from 20 % standing variation | 150 to 200 | 0.07 | 0.00 | 1.6 | 7.5 | 29.4 |

**Table S11**: The 10-kb scan repeated on filtered site sets (same procedure as the main scan: floor of 50 SNPs, lowest and highest 5 % of $D$) and the comparison of the bubbles in the resulting sweep-like, background and high-$D$ windows (values given as sweep-like / background / high-$D$; Mann–Whitney $U$ $p$ of each tail against the background, sweep-like / high-$D$). The thresholds are the 5 % quantiles of $D$ of the site set; the share of windows keeping their label is relative to the 6,791 windows of each tail of the main scan.

| Site set | SNPs (M) | Thresholds | Windows keeping their label (%): sweep-like / high-D | High-complexity bubbles (%) | TE-overlapping bubbles (%) | Longest path (median bp) | p high-complexity | p TE | p [illegible] p[illegible] |
|---|---|---|---|---|---|---|---|---|---|
| all SNPs | 38.5 | -1.97 / 2.15 | 100 / 100 | 23.6 / 30.6 / 37.2 | 77.7 / 58.3 / 67.2 | 1,872 / 743 / 1,059 | 1e-115 / 3e-52 | 3e-133 / 3e-15 | 5[illegible] 1[illegible] |
| random removal of as many sites as the DUP filter (control) | 34.5 | -1.96 / 2.15 | 92 / 92 | 23.6 / 30.6 / 37.2 | 77.8 / 58.3 / 67.2 | 1,956 / 740 / 1,085 | 6e-115 / 1e-50 | 4e-136 / 8e-16 | 6[illegible] 3[illegible] |
| without DUP-flagged sites | 34.5 | -2.18 / 1.71 | 65 / 65 | 23.1 / 30.5 / 35.9 | 77.6 / 58.8 / 57.0 | 1,829 / 755 / 696 | 4e-100 / 1e-55 | 1e-92 / 1e-31 | 6[illegible] 2[illegible] |
| without DUP-flagged sites and sites with more than 3 % heterozygous lines | 31.2 | -2.34 / 1.39 | 53 / 54 | 23.2 / 30.5 / 36.1 | 80.2 / 58.8 / 54.6 | 2,492 / 753 / 675 | 3e-93 / 5e-61 | 1e-111 / 9e-56 | 2[illegible] 9[illegible] |

**Table S12**: Genome × chromosome combinations whose distance to the members of the genome's own PCA group, relative to the genome's mean over the ten chromosomes and centred per chromosome, lies at least two standard deviations (across genomes) from the chromosome mean ($k = 81$; up to 40 strongest; all values in the file of Supplementary Table S15). Positive values: the genome is more distant from its group on this chromosome than on its other chromosomes; negative: closer. The last columns give the nearest genome in the genome-wide comparison and on the chromosome, and the distance to the genome-wide nearest genome on the chromosome against the mean over chromosomes.

| Cultivar | PCA group | Chromosome | Deviation to own group (%) | z | z to other groups | Nearest genome, genome-wide | Nearest genome on the chromosome | D to the gen[illegible] wide nearest [illegible] chromosome [illegible] mean |
| --- | --- | --- | --- | --- | --- | --- | --- | --- |
| TPD BC8S3 | Cluster 1 | 5 | +7 | +3.7 | +6.2 | W22 | W22 | 0.350 / 0.130 |
| LT2357 | Cluster 1 | 10 | +10 | +3.3 | +2.8 | B73 | Xu178 | 0.720 / 0.560 |
| NKH8431 | Cluster 1 | 9 | +7 | +3.3 | +2.1 | B73 | PH207 | 0.670 / 0.520 |
| NKH8431 | Cluster 1 | 1 | -5 | -3.0 | -2.1 | B73 | A632 | 0.550 / 0.520 |
| OH7B | Cluster 1 | 10 | +9 | +3.0 | +3.2 | LH145 | Mo17 | 0.760 / 0.640 |
| B73 | Cluster 1 | 2 | +7 | +2.9 | -0.8 | LH244 | LH244 | 0.160 / 0.310 |
| LH145 | Cluster 1 | 6 | -6 | -2.9 | -0.7 | A632 | A632 | 0.120 / 0.330 |
| Dan340 | Cluster 1 | 7 | -7 | -2.8 | -1.7 | OH43 | OH43 | 0.170 / 0.510 |
| TPD BC8S3 | Cluster 1 | 8 | -6 | -2.7 | -2.4 | W22 | W22 | 0.070 / 0.130 |
| LH145 | Cluster 1 | 8 | +6 | +2.7 | +2.0 | A632 | A632 | 0.340 / 0.330 |
| PHJ40 | Cluster 1 | 9 | -6 | -2.6 | +0.3 | Mo17 | PHB47 | 0.740 / 0.640 |
| Tx303 | Cluster 2 | 6 | +6 | +2.6 | +0.3 | OH43 | OH43 | 0.680 / 0.680 |
| K0326Y | Cluster 1 | 4 | +5 | +2.6 | +2.8 | M37W | M37W | 0.420 / 0.390 |
| A632 | Cluster 1 | 6 | -6 | -2.5 | -0.5 | LH145 | LH145 | 0.120 / 0.330 |
| A632 | Cluster 1 | 8 | +5 | +2.5 | +1.6 | LH145 | LH145 | 0.340 / 0.330 |
| Xu178 | Cluster 1 | 6 | +6 | +2.5 | +0.4 | LT2357 | RP125 | 0.740 / 0.600 |
| Il14H | Cluster 1 | 5 | +5 | +2.5 | +1.7 | Ia453-sh2 | P39 | 0.550 / 0.550 |
| OH43 | Cluster 1 | 7 | -6 | -2.4 | -1.4 | Dan340 | Dan340 | 0.170 / 0.510 |
| M37W | Cluster 1 | 7 | +6 | +2.3 | +1.7 | K0326Y | CML69 | 0.690 / 0.390 |
| Dan340 | Cluster 1 | 8 | +5 | +2.3 | +0.9 | OH43 | Jing92 | 0.660 / 0.510 |
| Xu178 | Cluster 1 | 9 | -5 | -2.3 | +0.8 | LT2357 | Dan340 | 0.650 / 0.600 |
| Hp301 | Cluster 2 | 9 | +5 | +2.2 | +1.1 | LH244 | PE0075 | 0.730 / 0.680 |
| LT2357 | Cluster 1 | 4 | -5 | -2.2 | -1.9 | B73 | B73 | 0.430 / 0.560 |
| Jing724 | Cluster 1 | 1 | -4 | -2.1 | -0.9 | PH207 | LH145 | 0.650 / 0.600 |
| Jing92 | Cluster 1 | 7 | -5 | -2.1 | -1.6 | OH43 | OH43 | 0.270 / 0.510 |
| huangzaosi | Cluster 1 | 3 | +4 | +2.1 | +0.7 | Chang7-2 | Chang7-2 | 0.700 / 0.440 |
| A632 | Cluster 1 | 4 | +4 | +2.1 | +0.5 | LH145 | LH145 | 0.520 / 0.330 |
| Chang7-2 | Cluster 1 | 3 | +4 | +2.1 | +2.1 | huangzaosi | Jing92 | 0.700 / 0.440 |
| A632 | Cluster 1 | 1 | -3 | -2.1 | -1.4 | LH145 | LH145 | 0.300 / 0.330 |
| Ky21 | Cluster 1 | 1 | +3 | +2.1 | +2.1 | B73 | M162W | 0.710 / 0.650 |
| PHB47 | Cluster 1 | 9 | -5 | -2.0 | +0.7 | LT2357 | PHJ40 | 0.480 / 0.590 |
| B73 | Cluster 1 | 6 | -4 | -2.0 | -0.9 | LH244 | LH244 | 0.330 / 0.310 |
| DK105 | Cluster 3 | 4 | +4 | +2.0 | +1.7 | P39 | P39 | 0.610 / 0.620 |
